# FusePert predicts transcriptional responses by integrating gene descriptions, prior knowledge graphs and expression profiles

**DOI:** 10.64898/2026.12.13.773655

**Authors:** Kangning Dong, Shihua Zhang

## Abstract

Pooled CRISPR screens measure transcriptional responses to thousands of perturbations, yet exhaustive profiling across genes, gene pairs and cellular contexts remains prohibitive. Most perturbation prediction methods model genes as targets or readouts, but rarely in both roles, and often use descriptions or prior graphs in isolation. Here we present FusePert, a neural network framework that models each gene in both roles by jointly integrating expression profiles, language-model embeddings of gene descriptions and multiple prior knowledge graphs. These embeddings initialize the representations, which a provenance-preserving multi-graph transformer refines by integrating complementary prior graphs. Across 12 perturbation benchmarks, FusePert outperforms seven existing methods in prediction accuracy and perturbation specificity and generalizes to held-out cellular contexts and unseen gene pairs. Beyond prediction, the fitted attention reweights prior connections and yields directed response and undirected functional networks that link perturbation targets to downstream programs. FusePert thus provides a unified framework for predicting and interpreting perturbation responses, showing how gene descriptions and prior graphs can be combined toward virtual-cell models.

## Introduction

Predicting how a cell responds to a genetic perturbation is central to functional genomics and prioritizing therapeutic targets. Pooled CRISPR screens coupled to single-cell RNA sequencing can now measure transcriptional responses to perturbations of thousands of genes in parallel.^1–3^ A genome-wide screen is comprehensive in targets but typically covers only one set of conditions. The same perturbation can elicit different responses across cell types or culture conditions.^4,5^ Gene pairs present a further challenge because the number of combinations grows quadratically with the number of targets and their joint effects can be non-additive.^6,7^ *In silico* prediction of these responses could help identify which genes to target, alone or in combination, to shift a cellular program in the desired direction for a given cell type.

Existing methods for predicting perturbation response broadly fall into three categories based on how they derive perturbation target representations. The first derives target representations from measured expression profiles. CPA learns a per-perturbation vector from training profiles and combines these vectors to predict untested combinations.^8^ The Ahlmann-Eltze linear model derives target representations from principal components of the training expression profiles.^9^ The second uses prior graphs to encode relationships between genes. GEARS learns target embeddings from a graph of shared Gene Ontology annotations, and TxPert integrates evidence from several biological graphs.^10,11^ The third uses language models to encode descriptions of gene function, as in Scouter and scLAMBDA.^12,13^ These approaches have improved prediction in their own settings, and they provide complementary information. Fusing these three sources of information into a single representation of each gene, with prior knowledge as input and measured responses as supervision, should therefore describe a target more completely than any one source alone.

Despite advances in learning representations from single-cell transcriptomes and in modeling distributions of perturbed cell states,^14–16^ benchmarks show that current methods often struggle to predict the transcriptional changes specific to each perturbation.^9,17,18^ Many perturbations elicit shared transcriptional changes, so even the mean response across training perturbations can correlate with the measured profile of a held-out target. To test whether a prediction captures perturbation-specific changes, Systema introduced centroid accuracy (CA), which measures how often a prediction is closer to the measured centroid of the correct perturbation than to that of another perturbation.^17^ On this metric, most methods scored only slightly above the perturbed-mean baseline when predicting responses to unseen single-gene perturbations.^17^

Limited perturbation specificity may in part reflect insufficient supervision for learning target representations. A screen typically targets only a subset of the genes it measures, yet it records how each measured gene responds across many perturbations. These responses reflect the gene’s upstream regulators, whereas its own perturbation effect reflects its downstream targets. Both provide complementary information about the gene’s function, suggesting that a representation learned from the readout role can supervise the target role. A gene’s measured responses to other perturbations could then help predict the transcriptional effects of perturbing that gene, even if it was never targeted during training.

To this end, we developed FusePert to predict transcriptional responses by modeling genes as both perturbation targets and expression readouts. FusePert combines four biological prior graphs with language-model embeddings of gene descriptions, yielding a unified representation of each gene from which it derives distinct target and readout vectors. These vectors are then combined with gene expression profiles of control cells to predict transcriptional responses to perturbations. Across 12 single-gene perturbation benchmarks, FusePert improved Pearson Δ by 12% and centroid accuracy by 8.5% over the strongest comparator for each metric. In seven held-out cellular contexts, the gains were larger: 61.8% higher Pearson Δ and 19.3% higher centroid accuracy than the best comparator for each metric. Modeling genes as both targets and readouts also allows us to investigate perturbation-informed gene networks. From the learned representations, we derived a directed network that scores each target–readout pair and an undirected network that connects genes with similar representations. Together, these networks link targets to the transcriptional programs they are predicted to control, including for genes that were never perturbed.

## Results

### Overview of FusePert

FusePert predicts the transcriptional response to a single-gene or paired perturbation from the identities of the target genes and the expression profile of matched control cells (**Fig. 1**). The model first encodes the mean expression profile of control cells matched to the perturbed cell by cellular context and batch, yielding a basal cell state (**Fig. 1a** and **Methods**, “Batch-matched control expression”). For a single-gene perturbation, the model transforms the perturbation target vector into a shift that is added to this state. For a pair, it sums the two target vectors before applying the same nonlinear transformation, allowing the joint response to depart from additivity. For each measured gene, the decoder uses the dot product of its readout vector and the perturbed cell state to predict that gene’s expression rate (**Fig. 1b** and **Methods**, “FusePert architecture”).^19^

**Fig. 1.**
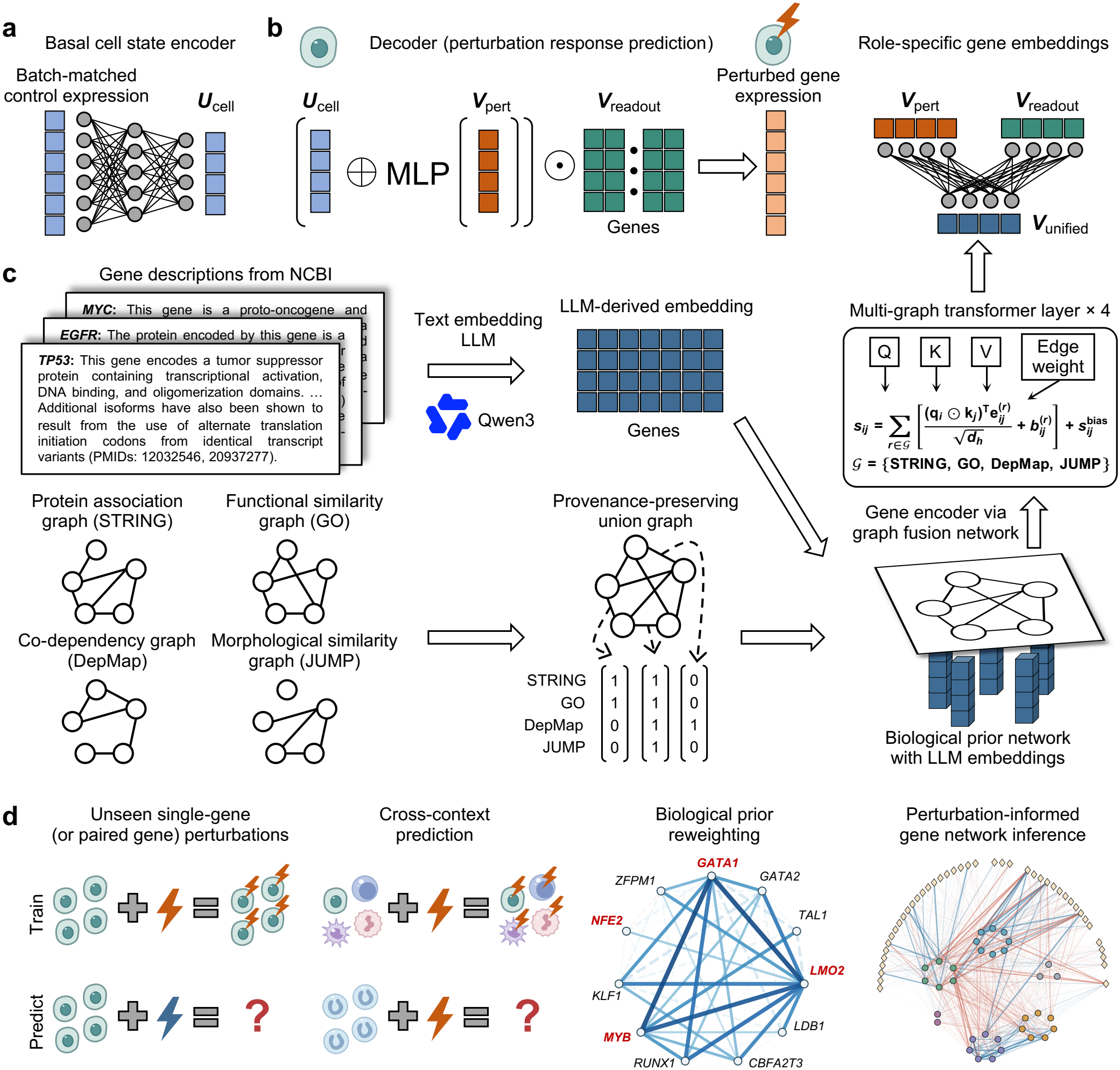
Overview of FusePert. **a**, The cell encoder estimates the basal cell state (***U***_cell_) from the mean expression of control cells matched by cellular context and batch. **b**, Prediction of post-perturbation expression. A multilayer perceptron transforms the target vector, or the sum of both target vectors for a gene pair, into a shift that is added to the basal cell state. The decoder predicts each gene’s expression from the inner product of its readout vector and the resulting perturbed state. **c**, Gene encoding by graph fusion. A multi-graph transformer refines Qwen3-Embedding-8B embeddings of NCBI gene descriptions on a union graph that records which sources support each edge. Two projections map the unified representation (***V***_unified_) to a perturbation target vector (***V***_pert_) and an expression readout vector (***V***_readout_). **d**, FusePert predicts responses to unseen single-gene perturbations, untested gene pairs and perturbations in held-out cellular contexts. The fitted model also reweights prior connections and supports perturbation-informed gene network inference.

FusePert derives the perturbation target and readout vectors for each gene from a single graph fusion encoder (**Fig. 1c**). The gene encoder has two inputs: gene-description embeddings from Qwen3-Embedding-8B and a provenance-preserving union graph. The embeddings provide the initial node features. The union graph combines edges based on protein associations (STRING), shared functional annotations (Gene Ontology), gene co-dependency in CRISPR knockout screens (DepMap) and morphological similarity after gene knockout (JUMP), retaining a label for each source that supports an edge. A multi-graph transformer updates each gene’s embedding by weighting its neighbors according to the representations of both genes and the sources supporting their connection (**Methods**, “Gene encoding by graph fusion” and **Supplementary Note 1**).^10,20^ Two learned projections map the resulting unified gene representation to the perturbation target vector and the expression readout vector used by the decoder. We evaluated the model’s predictions for unseen single-gene perturbations, untested gene pairs and perturbations in held-out cellular contexts. We also examined how each prior source contributed to the reweighting of individual connections and used the learned gene representations to infer perturbation-informed gene networks (**Fig. 1d**).

### FusePert improves accuracy and specificity for predicting unseen single-gene perturbations

We evaluated the accuracy and specificity of FusePert’s predictions for unseen targets across 12 single-gene perturbation benchmarks spanning CRISPR interference, activation and knockout (see the “Data description” subsection of the **Methods**). We calculated Pearson correlations between predicted and measured expression changes across all 5,000 readout genes (Pearson Δ) and across the 50 genes with the largest absolute measured changes (Pearson Δ Top-50). For perturbation specificity, we used centroid accuracy (CA), which measures the fraction of alternative perturbations whose measured centroids are farther from the prediction than the correct centroid (**Supplementary Fig. S1a**).^17^ Each method was evaluated on the test targets it covered (**Supplementary Table S1**). FusePert had the highest mean score across benchmarks on all three metrics, with relative gains of 8.5–13.0% over the strongest external comparator for each metric (**Fig. 2a**, with individual FusePert runs shown in **Supplementary Fig. S1b**). Across all 5,000 readout genes, FusePert achieved a mean Pearson Δ of 0.448, compared with 0.399 for TxPert-2G. The advantage was larger for the 50 strongest measured responses, with a mean Pearson Δ Top-50 of 0.655 for FusePert and 0.579 for TxPert-2G. FusePert also had higher perturbation specificity, with a mean CA of 0.635 for FusePert and 0.586 for scLAMBDA. To match the two graphs used by TxPert-2G, we also evaluated FusePert-2G, a variant restricted to STRING and Gene Ontology. FusePert-2G outperformed TxPert-2G on all three metrics in 11 of 12 benchmarks. HepG2 was the exception, where it was higher on Pearson Δ Top-50 and CA (**Fig. 2a**).

**Fig. 2.**
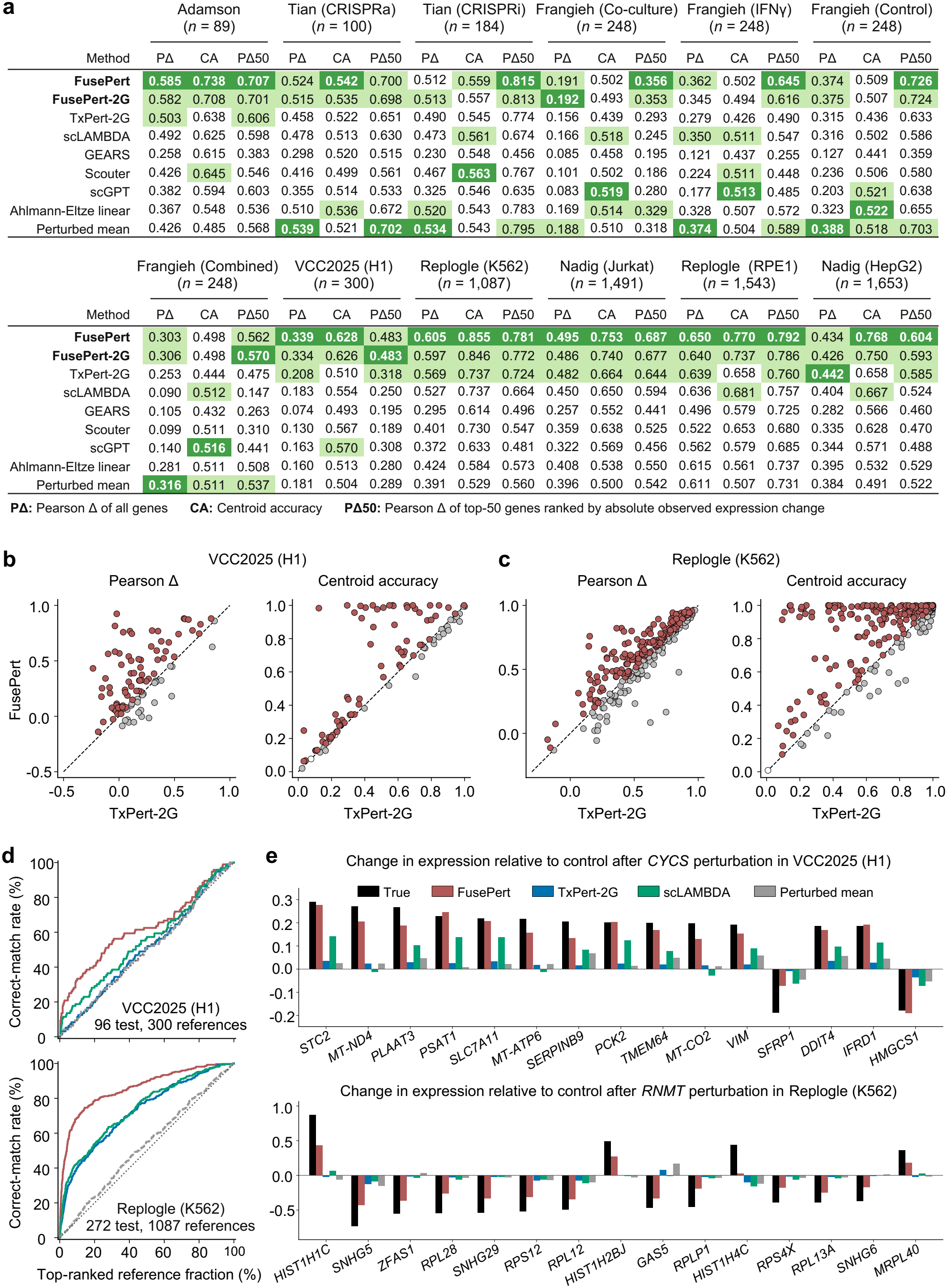
Transcriptional responses to unseen single-gene perturbations. **a**, Prediction accuracy and perturbation specificity across 12 single-gene perturbation benchmarks. Scores are Pearson Δ, Pearson Δ Top-50 and centroid accuracy (CA), averaged across five fits for models trained with multiple seeds. Dark green marks first place and light green marks second and third place. *n* denotes the number of distinct target genes in each dataset. **b**, Per-target Pearson Δ and CA for 97 shared test targets in H1 cells. Each point plots the FusePert score against the TxPert-2G score for one target. **c**, Per-target Pearson Δ and CA for 272 shared test targets in K562 cells. In b and c, red indicates a higher FusePert score, gray a higher TxPert-2G score and white a tie. **d**, Retrieval of the correct perturbation in H1 and K562. For each predicted profile, measured profiles are ranked by increasing Euclidean distance. Curves show the percentage of predictions for which the correct perturbation falls within the indicated top fraction. The diagonal denotes random ranking. **e**, Measured and predicted changes in mean log-normalized expression relative to matched controls after perturbation of *CYCS* in H1 (top) or *RNMT* in K562 (bottom). Each panel shows the 15 genes with the largest absolute measured changes, excluding the perturbed gene. Panels b–e show results for seed 2026.

The gain in specificity held for individual targets, not only in the benchmark mean. FusePert achieved a higher CA than TxPert-2G for 70 of 97 shared test targets in H1 cells (**Fig. 2b**, right) and 195 of 272 in K562 cells (**Fig. 2c**, right). Across most rank cutoffs, FusePert retrieved the correct perturbation more often than TxPert-2G in both H1 and K562 cells (**Fig. 2d**). In K562, this gain in perturbation specificity translated into a nearly threefold increase in top-ten retrieval rate, from 8.8% with TxPert-2G to 26.1% with FusePert (**Supplementary Fig. S1c**).

FusePert also recovered the direction and magnitude of the strongest responses. As illustrative examples, we examined *CYCS* perturbation in H1 cells and *RNMT* perturbation in K562 cells, excluding the target gene and focusing on the 15 genes with the largest absolute measured changes (**Fig. 2e**). In both examples, FusePert predicted the correct direction for all 15 genes and had the lowest mean absolute error in response magnitude among the four methods shown. TxPert-2G achieved the highest mean Pearson Δ among the external comparators across the 12 benchmarks (**Fig. 2a**), yet consistently underestimated the magnitude of the strongest responses in these two examples. It predicted the smallest mean absolute changes of the four methods (0.025 log-normalized units in H1 and 0.042 in K562), compared with measured values of 0.215 and 0.508, respectively. After *RNMT* perturbation in K562 cells, FusePert correctly predicted the direction of change for two induced histone genes, *HIST1H2BJ* and *HIST1H4C*, whereas both TxPert-2G and scLAMBDA predicted decreases (**Fig. 2e**, bottom). When genes were ranked by predicted absolute change, FusePert recovered modestly more of the 50 strongest measured responders, 11.3 versus 10.1 in H1 (scLAMBDA) and 21.1 versus 20.1 in K562 (TxPert-2G) (**Supplementary Fig. S1d**). Taken together, these results show that FusePert more accurately predicts transcriptional changes induced by unseen single-gene perturbations and better distinguishes responses elicited with different targets.

### Effects of training target coverage, model design and biological priors

To test whether FusePert could distinguish unseen perturbations when few targets were available for training, we subsampled the K562 training targets and evaluated the same held-out targets at each training set size (see “Ablation studies” in **Methods, Fig. 3a** and **Supplementary Fig. S2a, b**). At 20% coverage, FusePert still led on both Pearson Δ (0.524 versus 0.479 for TxPert-2G) and CA (0.774 versus 0.659 for Scouter). At 5% coverage, FusePert’s Pearson Δ was comparable to that of scLAMBDA, while its CA remained the highest among the methods tested. Even a gene withheld as a target contributes a training signal through its measured responses to other perturbations, which may explain why specificity held at low coverage.

**Fig. 3.**
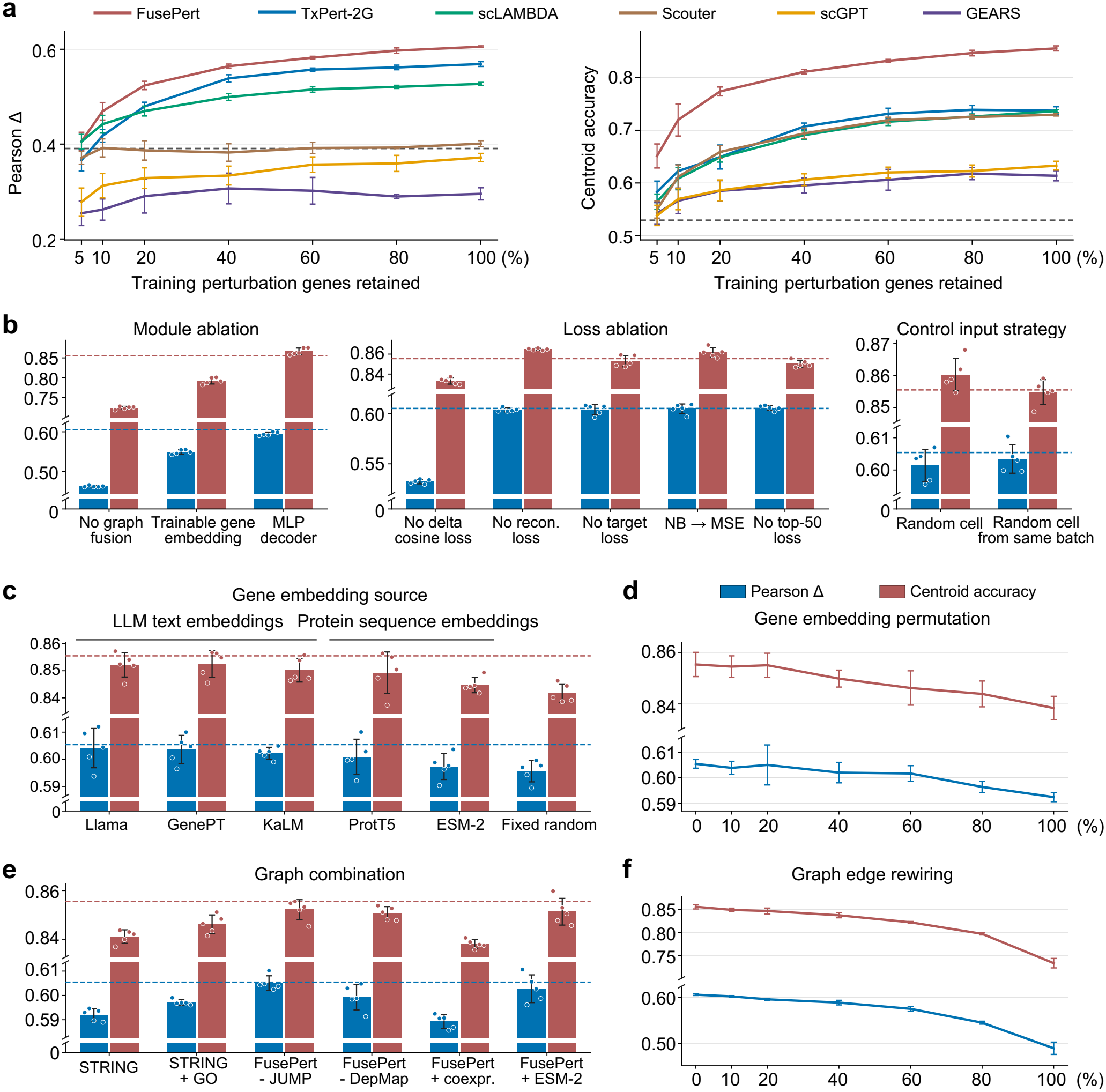
Model ablations in K562 cells. **a**, Prediction accuracy (Pearson Δ) and perturbation specificity (centroid accuracy, CA) across six methods at training target coverage levels ranging from 5% to 100%. All methods used the same training subsets and the same 272 test targets. The dashed line in each plot marks the perturbed-mean score calculated from the full training set. **b**, Pearson Δ and CA across model architectures, loss functions and control input strategies. **c**, Comparison of text embeddings, protein sequence embeddings and fixed random vectors as initial gene features. **d**, Pearson Δ and CA after shuffling Qwen embeddings among randomly selected genes. **e**, Comparison of prior graph combinations. We tested subsets of the four default graphs and added either a co-expression graph or a protein sequence similarity graph to the full set. **f**, Pearson Δ and CA as increasing fractions of edges are rewired within each prior graph. Across panels, model curves and bars show means across five fits; error bars show sample standard deviations and points over bars show individual fits. Dashed lines in **b, c** and **e** mark the corresponding scores for the full FusePert model.

We next examined which components supported these predictions using the full K562 training set (**Fig. 3b, Supplementary Fig. S2c, d** and **Supplementary Table S2**). Replacing the graph fusion encoder with an MLP reduced Pearson Δ from 0.605 to 0.463 and CA from 0.855 to 0.724. Retaining graph fusion but replacing the Qwen inputs with trainable, randomly initialized gene embeddings reduced Pearson Δ to 0.549 and CA to 0.792. Replacing the gene readout vectors and inner-product decoder with an MLP reduced Pearson Δ (0.605 to 0.595) and Pearson Δ Top-50 (0.781 to 0.765) but increased CA (0.855 to 0.866). The readout decoder thus improved expression accuracy but reduced specificity relative to the MLP decoder. Among the loss terms, removing the loss on the direction of the full expression response produced the largest decrease in Pearson Δ (to 0.532). The remaining loss terms changed Pearson Δ by less than 0.01. We also compared three control input strategies. Using the batch-matched mean control profile yielded a slightly higher mean Pearson Δ (0.605 versus 0.603 and 0.601) and less variation across five training seeds than sampling a single control cell from either the same batch or the full control pool. Together, these ablations indicate that a single representation built from prior knowledge as input and measured responses as supervision captures more of the target than either alone.

We then asked how much FusePert gained from the biological information in its initial gene features. All four text embeddings yielded only slightly higher mean Pearson Δ than either protein sequence embedding (0.602–0.605 versus 0.597–0.601; **Fig. 3c** and **Supplementary Fig. S2e**).^21^ Unexpectedly, fixed random gene vectors still yielded a Pearson Δ of 0.596, and permuting all available Qwen vectors among genes reduced it only to 0.592 (**Fig. 3d** and **Supplementary Fig. S2f**). Both exceeded the 0.549 obtained with trainable random vectors. Thus, with the prior graphs intact, FusePert retained most of its accuracy even when the input features contained little gene-specific biological information.

We next compared the contributions of different prior graph sources (**Fig. 3e** and **Supplementary Fig. S2g**). Starting from STRING and Gene Ontology (Pearson Δ of 0.597), adding DepMap raised Pearson Δ to 0.605, indistinguishable from the full model, whereas adding JUMP raised it to 0.599. JUMP connected 1,909 of the 5,653 genes in the K562 graph, compared with 5,181 for DepMap, which may partly explain its smaller contribution. Adding a co-expression or an ESM-2 sequence similarity graph to the four default graphs yields no further improvement. To test how much the predictions depended on which genes were connected, we randomly rewired all four graphs while preserving the number of edges in each source (**Fig. 3f** and **Supplementary Fig. S2f**). Rewiring reduced Pearson Δ from 0.605 to 0.489 and CA from 0.855 to 0.733. Both declines were larger than those observed after permuting the Qwen embeddings among genes, suggesting that the specific connections in the prior graphs were particularly important for predicting responses to unseen targets in K562 cells.

### FusePert generalizes effectively across cellular contexts

Predicting responses in a new cellular context poses an additional challenge, because the same perturbation can elicit different transcriptional changes across cell lines or culture conditions. We evaluated this setting by holding out each of four cell lines and, separately, each of three melanoma culture conditions (see the “Cross-context prediction settings” subsection of the **Methods**). FusePert ranked first on Pearson Δ, Pearson Δ Top-50 and CA in all seven held-out contexts (**Fig. 4a, Supplementary Fig. S3a**). Averaged across contexts, FusePert outperformed the strongest comparator for each metric by 61.8%, 77.7% and 19.3%, respectively.

**Fig. 4.**
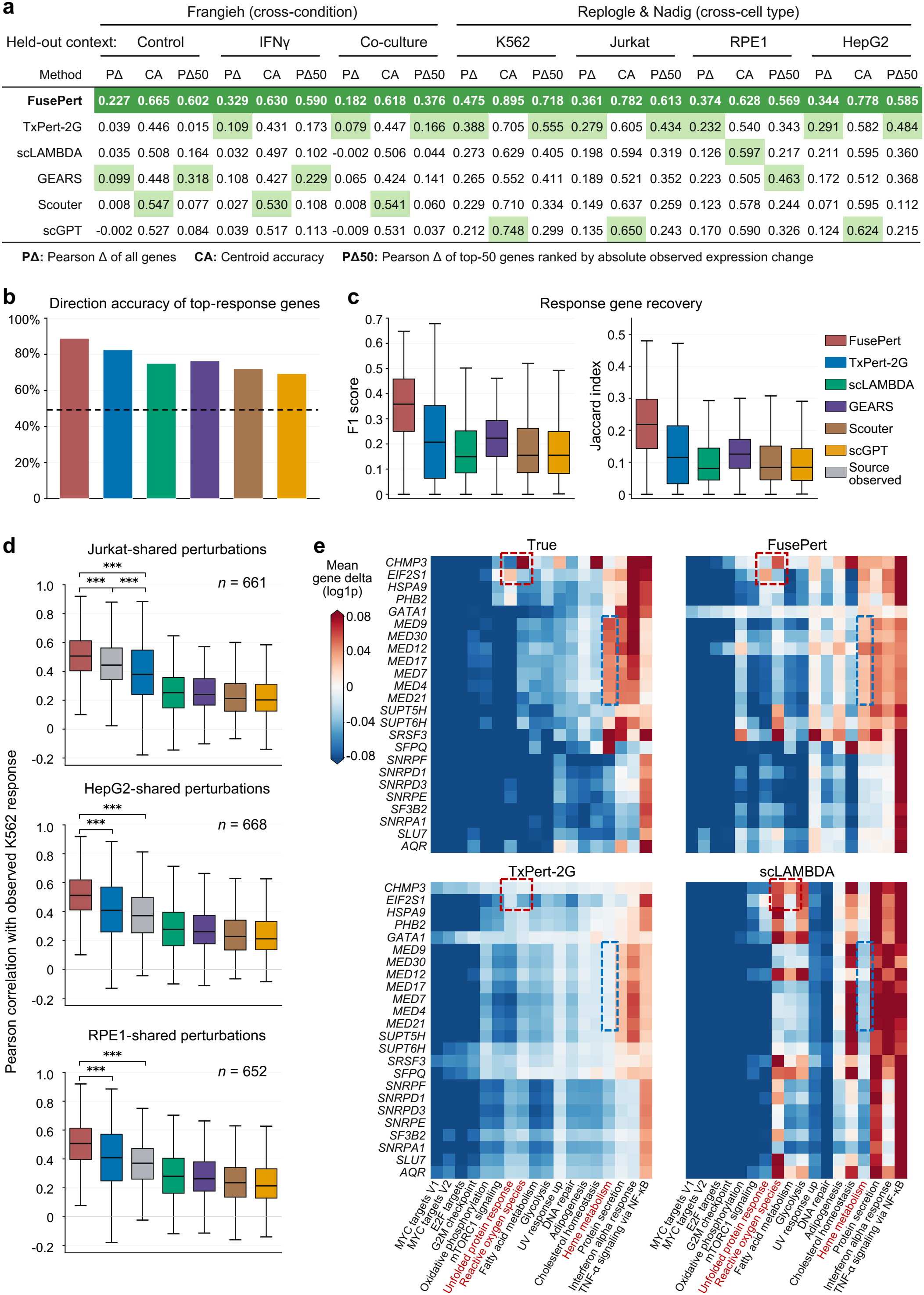
Prediction of perturbation responses across cellular contexts. **a**, Prediction accuracy and perturbation specificity across three held-out melanoma culture conditions and four held-out cell lines. Scores are Pearson Δ, centroid accuracy (CA) and Pearson Δ Top-50, averaged over the targets evaluated for each method in one fit per context (seed 2026). Dark and light green mark the highest and second-highest scores in each column, respectively. **b**, Direction accuracy for the 50 genes with the largest absolute measured expression changes per perturbation in held-out K562 cells. Bars show the mean percentage of correct signs across 1,057 perturbations shared by all six methods. **c**, Recovery of responsive genes for the same K562 perturbations, measured by signed F1 and Jaccard scores. A hit requires an absolute change of at least 0.10 log-normalized units in both the predicted and measured profiles, with matching signs. **d**, Pearson correlations with measured K562 responses for model predictions and for direct transfer from another cell line. Gray boxes use the measured response to the same perturbation in Jurkat, HepG2 or RPE1. In **c** and **d**, boxes span the interquartile range (IQR), center lines mark medians and whiskers extend to the most extreme values within 1.5 × IQR of the box. Three asterisks indicate Bonferroni-adjusted *P* < 0.001 (two-sided paired Wilcoxon signed-rank tests). **e**, Measured and predicted Hallmark pathway responses to single-gene perturbations in held-out K562 cells. Heatmaps show the 24 perturbations with the largest mean squared measured responses across pathways and the 18 pathways with the greatest measured variance across perturbations. Color indicates the mean expression change across pathway genes on a common scale.

In held-out K562 cells, FusePert identified the most responsive genes and predicted their direction of change more accurately than existing methods. Across 1,057 targets, FusePert predicted the direction of 88.7% of the 50 strongest measured changes on average, compared with 82.4% for TxPert-2G (**Fig. 4b**). Among the 50 genes that FusePert predicted would change most, 57.1% showed a measured change of at least 0.10 log-normalized units in the predicted direction, compared with 49.3% for TxPert-2G (**Supplementary Fig. S3b**). Using signed matches at a 0.10 threshold (**Methods**, “Evaluation metrics”), FusePert had the highest median F1 score (0.358) and Jaccard index (0.218) across the 1,057 perturbations, followed by GEARS (0.223 and 0.125, respectively; **Fig. 4c**). Ranking genes by absolute predicted change also gave FusePert the highest median AUROC for detecting responsive genes (**Supplementary Fig. S3e**).

FusePert also captured cell-line-specific responses better than direct transfer from another cell line. Across the 661 targets shared by Jurkat and K562, FusePert was the only model to exceed direct transfer from Jurkat in median Pearson Δ (0.506 versus 0.444, **Fig. 4d**). For individual targets, FusePert outperformed direct transfer for 77.9% of those shared with Jurkat, 93.1% of those shared with HepG2 and 88.8% of those shared with RPE1 (**Supplementary Fig. S3g**).

We also assessed whether FusePert identified the perturbations that most strongly affected each Hallmark gene set in K562 cells.^22^ FusePert achieved the highest mean Spearman correlation between predicted and measured pathway responses (**Supplementary Fig. S3h** and **Supplementary Table S3**). **Fig. 4e** shows the 24 perturbations with the strongest measured responses across pathways and the 18 pathways whose responses varied most across perturbations. Perturbing *CHMP3* decreased the mean expression of unfolded protein response genes and increased that of reactive oxygen species pathway genes, whereas perturbing *EIF2S1* had the opposite effect on both gene sets (**Fig. 4e**, red boxes). FusePert was the only model shown that recovered all four directions. All seven Mediator subunit perturbations shown increased the mean expression of heme metabolism genes (**Fig. 4e**, blue boxes). FusePert recovered all seven increases, whereas TxPert-2G and scLAMBDA predicted decreases. Together, these results show that FusePert captured both the direction of the strongest gene responses and the coordinated changes in expression programs in a held-out cell line.

### FusePert captures non-additive transcriptional responses to paired gene perturbations

Genetic interactions can amplify or buffer the transcriptional response expected from adding two single-gene effects. In the Norman K562 CRISPRa screen, predictions from several methods correlated well with the measured transcriptional responses to joint gene activation (see the “Paired perturbation prediction settings” subsection of the **Methods**).^6,9^ In the combination holdout, FusePert, Scouter and scLAMBDA achieved similar Pearson Δ values (0.861–0.867), and simply adding the two measured single-gene responses yielded 0.882. In the gene holdout, FusePert achieved a Pearson Δ of 0.767, compared with 0.758 for TxPert-2G, 0.757 for scLAMBDA and 0.747 for the additive baseline (**Fig. 5a** and **Supplementary Note 2**).

**Fig. 5.**
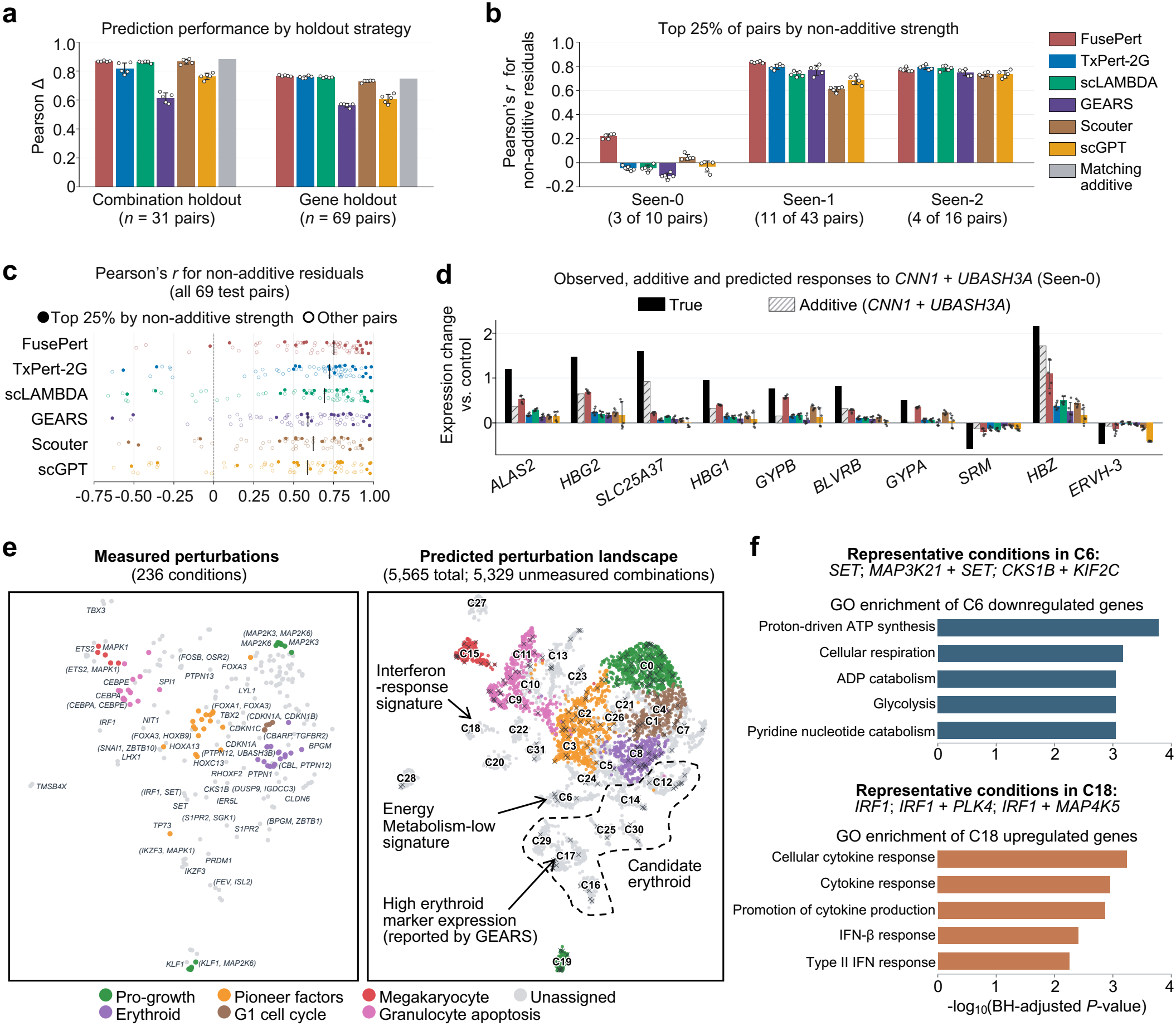
Transcriptional responses to paired gene perturbations. **a**, Pearson Δ for the combination and gene holdouts in the Norman K562 CRISPRa screen. The matching additive baseline sums the single-gene responses available during training and substitutes the mean training response for any missing response. **b**, Pearson’s *r* for non-additive residuals in the top 25% of pairs by non-additive strength within each Seen group. Seen-0, Seen-1 and Seen-2 indicate how many genes in a pair were perturbed individually during training. The non-additive residual is Δ_*a,b*_ −Δ_*a*_ −Δ_*b*_ . Pairs are ranked by their mean squared measured non-additive residual. Correlations use the 50 genes with the largest absolute measured non-additive residuals per pair. **c**, Non-additive residual correlations for all 69 gene-holdout pairs. Each point represents one pair, averaged across five fits. Filled points mark the pairs selected in **b**. **d**, Expression changes relative to control after joint activation of *CNN1* and *UBASH3A* (Seen-0). For the ten genes with the largest absolute measured residuals, black bars show the observed response, hatched bars the additive expectation and colored bars the predictions. In **a, b** and **d**, model bars show means across five fits, points show individual fits and error bars show sample standard deviations. **e**, UMAP of perturbation profiles predicted by FusePert after training on all 236 measured conditions. The left panel shows these conditions colored by reference phenotype. The right panel shows all 5,565 predicted profiles, including 5,329 unmeasured pairs, on the same map. The dashed outline marks candidate erythroid clusters. C17 is annotated with the high erythroid marker signature previously reported by GEARS.^11^ **f**, Gene Ontology biological processes enriched among genes predicted to decrease in C6 (top) or increase in C18 (bottom). Bars show the five most enriched terms by −log_10_ of the Benjamini–Hochberg-adjusted *P* value.

The powerful performance of the additive baseline motivated us to focus on gene pairs with pronounced non-additive effects. For each pair, we calculated Pearson’s r between predicted and measured non-additive residuals across the 50 genes with the largest absolute measured residuals (**Supplementary Note 1**). When neither gene had been perturbed during training (Seen-0), the strongest non-additive responses were difficult to predict. For the top 25% of pairs by non-additive strength in this group, FusePert had the highest mean residual correlation (0.218 across three pairs), followed by Scouter (0.045). The other four methods had negative mean correlations (**Fig. 5b** and **Supplementary Fig. S4a**). Across all 69 test pairs in the gene holdout, FusePert had the highest median residual correlation (0.752 versus 0.725 for TxPert-2G, **Fig. 5c**).

Joint activation of *CNN1* and *UBASH3A* produced the strongest measured non-additive response in the Seen-0 group (**Fig. 5d**). Among the six models, FusePert predicted the expression change closest to the measured value for nine of the ten genes with the largest absolute measured residuals. For *GYPA*, joint activation increased expression by 0.500 log-normalized units, compared with an additive expectation of 0.020. FusePert predicted an increase of 0.348, whereas the other models predicted increases of 0.007–0.224. For this unseen target pair, FusePert best captured the magnitude of expression changes in genes whose responses departed most from additivity.

### *In silico* prediction extends the Norman screen to all pairwise gene combinations

The number of possible gene combinations across all sizes grows exponentially with the number of targets, making *in silico* prediction essential for exploring untested multigene perturbations. Even for two-gene perturbations, the Norman screen measured only 131 of the 5,460 possible pairs among its 105 targets. To explore the transcriptional programs that untested combinations might elicit, we trained FusePert on all measured perturbations and grouped the predicted single- and paired-perturbation profiles into 32 clusters (Leiden clustering with resolution=1.0; **Fig. 5e, Supplementary Note 4** and **Supplementary Table S4**).^23^ One cluster, C17, resembled the high erythroid marker phenotype previously predicted by GEARS.^11^ Among nine candidate erythroid clusters, C17 had the highest mean predicted expression across 12 erythroid markers and contained 198 untested gene pairs predicted to share this signature (**Supplementary Fig. S4d–f**).

Beyond the erythroid clusters, Gene Ontology enrichment analysis of genes with the largest predicted expression changes linked C6 to energy metabolism and C18 to interferon responses. The measured *IRF1* + *SET* pair clustered with *SET* alone in C6, where genes predicted to decrease were enriched for cellular respiration and ATP synthesis. The untested pairs *IRF1* + *PLK4* and *IRF1* + *MAP4K5* clustered with *IRF1* alone in C18, where genes predicted to increase were enriched for cytokine and interferon responses (**Fig. 5e, f** and **Supplementary Tables S4** and **S5**). These predictions can guide experimental follow-up by linking untested gene pairs to specific transcriptional programs.

### Provenance-preserving attention reweights prior connections in a cell-type-specific manner

FusePert combines language model embeddings of gene descriptions with biological prior networks. However, these general priors do not specify which connections are the most relevant in a given cell type. FusePert’s provenance-preserving graph transformer enables the model to integrate the prior networks and reweight their connections using perturbation responses measured in the cell type of interest. For each connection, we measured how much it stood out from other incoming connections to the same gene by subtracting its mean pre-softmax attention score from its own score. We termed this difference the neighborhood relative attention margin (NRAM). Because the transformer retains the source labels of each connection, we could then attribute the margin to each prior source (**Fig. 6a** and **Supplementary Note 1**).

**Fig. 6.**
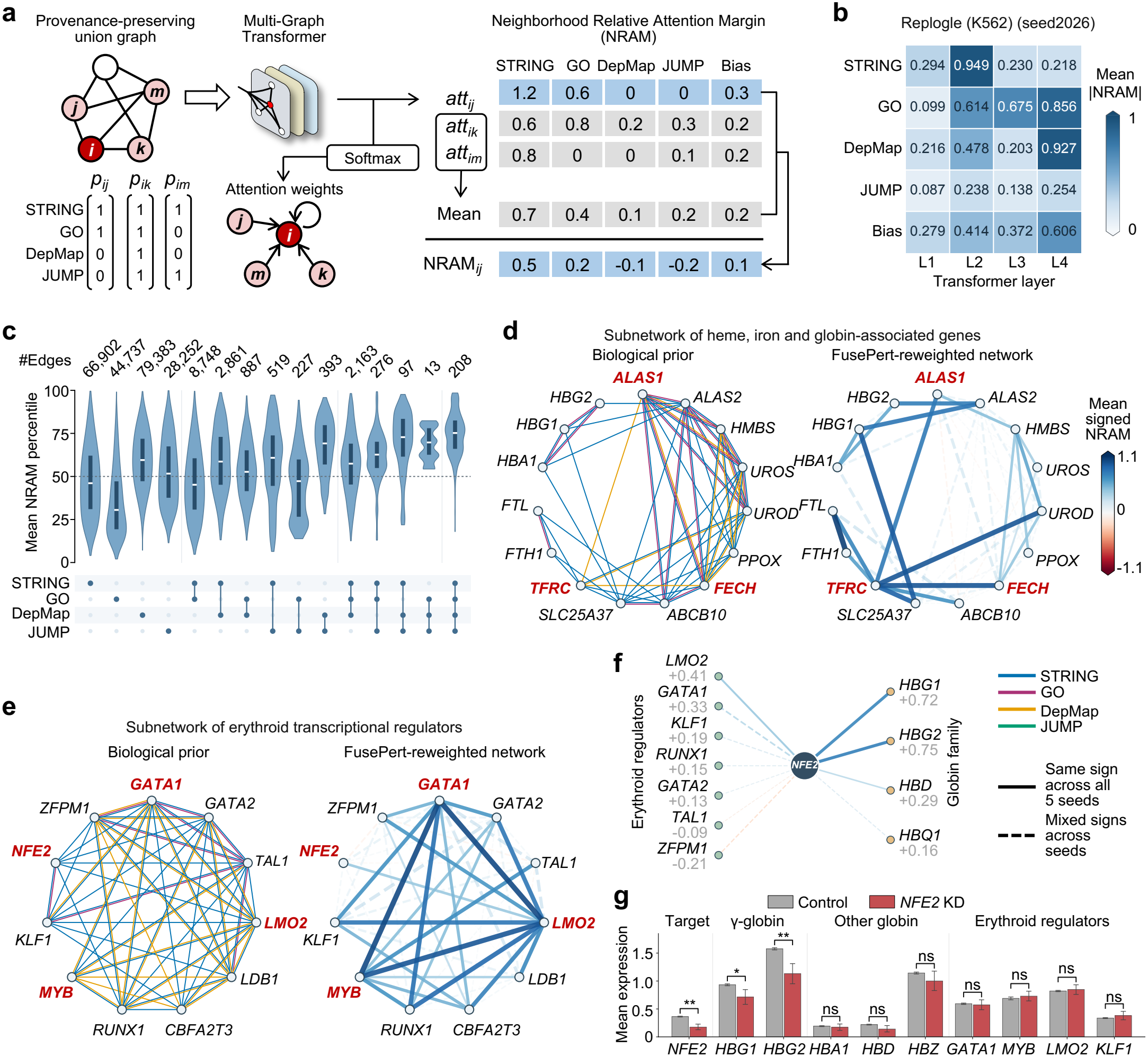
Attention-based reweighting of prior networks in K562 cells. **a**, Calculation of the neighborhood relative attention margin (NRAM). **b**, Layer-wise contributions of the four prior sources and the bias term. Color and values show the mean absolute component margin across non-self edges (seed 2026). **c**, NRAM percentile ranks for 235,666 non-self edges grouped by prior support. Each violin shows within-fit percentile ranks averaged across five fits. White lines mark medians and dark bars span the interquartile range. Dots identify supporting sources and numbers give edge counts. **d**, Prior and reweighted connections among genes involved in heme synthesis, iron metabolism and globin production. **e**, Prior and reweighted connections among erythroid transcriptional regulators. In **d** and **e**, colored lines on the left identify the sources supporting each edge. **f**, Reweighted connections linking *NFE2* to seven erythroid regulators and four globin genes. Labels give mean signed NRAM across five fits. In **d–f**, blue and red edges indicate positive and negative mean margins, respectively, and width indicates magnitude. Solid edges had the same sign in all five fits and dashed edges had mixed signs. **g**, Expression of *NFE2*, globin genes and erythroid regulators after *NFE2* knockdown in the genome-wide K562 CRISPRi screen. Bars show batch-matched mean expression. Error bars show 95% confidence intervals from paired bootstrap resampling of 108 batches. One and two asterisks denote adjusted *P* < 0.05 and *P* < 0.01, respectively, and ns denotes adjusted *P* ≥ 0.05 (two-sided within-batch permutation tests with Benjamini–Hochberg correction).

The relative contributions of the four priors changed across transformer layers in K562 cells. In all five fits, the four sources contributed most similarly in the first layer. STRING made the largest contribution in the second layer in four of the five fits. GO peaked in the second layer in three fits, whereas DepMap and JUMP consistently peaked in the third or fourth layer (**Fig. 6b** and **Supplementary Fig. S5a**). These patterns suggest that the earlier layers draw more heavily on protein associations and functional annotations, whereas the later layers rely more on the knockout phenotypes captured by DepMap and JUMP.

We next ranked prior connections by their NRAM. Overall, FusePert tended to assign higher weights to connections supported by more prior sources (**Fig. 6c**). Among connections supported by a single source, those from DepMap ranked modestly higher as a group (median percentile rank of 59.5). This pattern reflects FusePert’s ability to weight connections differently depending on which prior supports them. In the heme, iron and globin subnetwork, DepMap alone linked *TFRC* to both *ALAS1* and *FECH*. Both connections scored above their neighborhood means in every fit and ranked in the top 10% of all prior connections when percentile ranks were averaged across fits (**Fig. 6d** and **Supplementary Fig. S5b**). The *TFRC–ALAS1* connection is consistent with pathway-level evidence linking transferrin availability to aminolevulinate synthesis in K562 cells.^24^ Separate knockout studies in K562 cells support the *TFRC–FECH* connection through the respective roles of these genes in iron uptake and hemoglobin accumulation.^25,26^

Given the erythroid differentiation potential of K562 cells, we next asked which connections FusePert prioritized among regulators of the erythroid program. Of the 49 prior connections among these regulators, the three with the highest mean margins linked *GATA1, LMO2* and *MYB* to one another. All three were supported by STRING and DepMap and had positive margins in every fit (**Fig. 6e** and **Supplementary Fig. S5c**). By contrast, connections involving *NFE2*, a key regulator of erythroid differentiation,^27^ showed lower mean margins, with negative values for its links to *TAL1* and *ZFPM1*. Consistent with the low margin for the *NFE2*–*TAL1* connection, reciprocal knockdown experiments in K562 cells found that reducing either factor had little effect on the expression of the other.^28^

We then expanded the analysis from erythroid regulators to all 117 neighbors of *NFE2* in the reweighted network (**Fig. 6f** and **Supplementary Fig. S6a–c**). The fetal γ-globin genes *HBG2* and *HBG1* ranked fourth and sixth, respectively, with positive margins in all five fits. The K562 essential-gene screen used to train and test FusePert did not target *NFE2*. We therefore used the genome-wide K562 CRISPRi screen to ask whether the higher-ranked globin genes responded more strongly to *NFE2* knockdown.^3^ *NFE2* knockdown reduced *HBG2* and *HBG1* expression by 0.445 and 0.220 log-normalized units, respectively (adjusted *P* = 0.0033 and 0.028), compared with a non-significant decrease of 0.080 for *HBD* (**Fig. 6g** and **Supplementary Fig. S6d**). The absolute value changes of the four erythroid regulators shown in **Fig. 6g** are less than 0.05 log-normalized units. Together, these results show that FusePert can use attention to integrate and reweight connections from multiple prior networks, yielding a cell-type-specific biological prior network.

### FusePert links perturbation targets to downstream gene programs through two complementary networks

Modeling genes as both perturbation targets and expression readouts allowed us to ask which genes respond to a given perturbation and which of those genes share a function. We derived two networks from the FusePert model trained on K562 cells (**Fig. 7a**). The directed response network (FusePert-resp) scores each target–readout pair by the cosine similarity between the target-induced shift in cell state and the readout vector. The sign indicates the predicted response direction, and the magnitude ranks potential responders. The undirected functional network (FusePert-func) connects genes by the similarity of their centered unified representations (**Supplementary Note 1**).

**Fig. 7.**
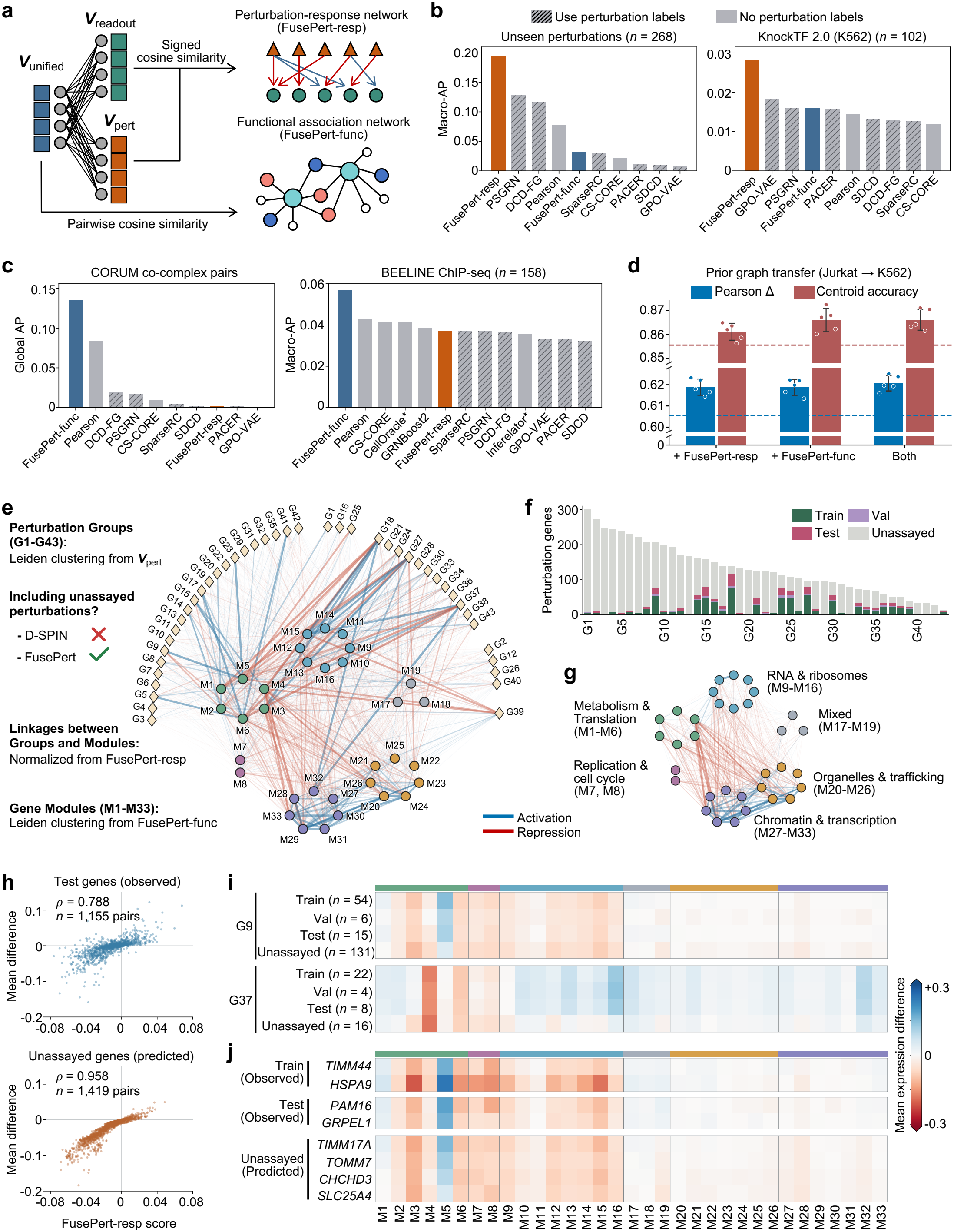
Perturbation-informed networks of transcriptional responses and functional associations. **a**, Construction of the directed response network from target-induced shifts and readout vectors (FusePert-resp) and the undirected functional network from centered unified gene vectors (FusePert-func). **b**, Mean average precision for recovering response genes across 268 held-out K562 perturbations and 102 KnockTF transcription factors. Hatching identifies baselines trained with perturbation labels. **c**, Average precision for CORUM co-complex pairs (pooled) and BEELINE ChIP-seq targets (mean across 158 factors). Asterisks identify CellOracle without motif restriction and Inferelator without a prior edge matrix. **d**, K562 prediction accuracy and specificity with Jurkat-derived networks added to the four prior graphs. Points show five fits, bars and whiskers show means and sample standard deviations, and dashed lines mark the four-prior model. **e**, Connections between 43 perturbation groups and 33 functional modules. Edges represent signed response scores centered by group and module. **f**, Number of targets in each perturbation group, colored by training, validation, test or unassayed status. **g**, Network of similarities among the 33 functional modules, annotated by biological program. **h**, Uncentered group–module score versus mean module expression change. Each point represents one group–module pair for held-out targets (top, 1,155 pairs with measured responses) or unassayed targets (bottom, 1,419 pairs with predicted responses). **i**, Mean module responses for perturbation groups G9 and G37 by split. **j**, Module responses for eight individual G9 targets. In i and j, colors show measured changes for assayed targets and predicted changes for unassayed targets.

The two networks captured different relationships in K562 cells. FusePert-resp performed best in recovering the top-50 responsive genes for each of 268 held-out perturbations, with a mean average precision (AP) of 0.194 versus 0.128 for PSGRN (**Fig. 7b** and **Supplementary Fig. S7a**). It also ranked first on the KnockTF reference of 121 experiments covering 102 factors, even though absolute AP was low for all methods (**Supplementary Fig. S7b** and **Supplementary Table S6**).^29^ FusePert-func performed best in recovering pairs of proteins in the same CORUM complex and transcription factor–target pairs in the BEELINE ChIP-seq reference (**Fig. 7c**).^30,31^ Networks inferred in one cell line could also serve as priors in another. Adding both Jurkat-derived networks to the four K562 priors modestly improved mean Pearson Δ and centroid accuracy across five fits (**Fig. 7d**).

Perturbing different genes in the same pathway can reveal a shared response involving several cellular processes.^3,32^ To identify these responses in K562 cells, we combined FusePert-resp and FusePert-func in a single map linking perturbation targets to downstream gene programs (**Fig. 7e**). We grouped 5,653 genes by their predicted shifts in cell state (MLP 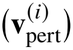 for gene *i*), yielding 43 perturbation groups that included 4,566 unassayed targets (**Fig. 7f** and **Supplementary Fig. S8a**). FusePert-func defined 33 functional modules among 5,632 genes (**Fig. 7g, Supplementary Fig. S8b, c** and **Supplementary Tables S7–S10**). We used FusePert-resp to link each perturbation group to each functional module by averaging the signed scores from the group’s targets to the module’s readout genes (**Supplementary Note 5**). Across 1,155 pairs represented by held-out targets, these scores tracked the measured changes in module expression (Spearman ρ = 0.788, **Fig. 7h**, top). For unassayed targets, the scores agreed with the model’s own predicted expression changes (ρ = 0.958 across 1,419 pairs, **Fig. 7h**, bottom). Unlike D-SPIN, which requires experimentally profiled knockdowns, FusePert can assign unassayed targets to perturbation groups based on their predicted shifts in cell state.^32^

We examined two perturbation groups whose member genes were enriched for mitochondrial protein import (G9) and cytoplasmic translation (G37), respectively (**Supplementary Tables S8–S10**). Across all 33 functional modules, signed network scores tracked the measured module responses for the 15 G9 and eight G37 targets held out from training (Spearman ρ = 0.924 and 0.875, respectively; **Fig. 7h, i**). For the held-out G9 targets, the network predicted a decrease in M3, enriched for cellular respiration genes, and an increase in M5, enriched for plasma membrane amino acid transport genes; both changes were observed. For the held-out G37 targets, the predicted decrease in the cytoplasmic translation module and increase in the proteasome/NEDD8 module were likewise observed (**Fig. 7i** and **Supplementary Fig. S9d**). The G9 response was also evident for individual components of the mitochondrial presequence import motor.^33^ Knockdown of the held-out targets *PAM16* and *GRPEL1* reproduced the decrease in respiration gene expression and the increase in amino acid transport gene expression seen for the training targets *HSPA9* and *TIMM44* (**Fig. 7j**). For the unassayed G9 members *TIMM17A* and *TOMM7*, the model predicts the same opposing changes in respiration and amino acid transport gene expression.

## Conclusion and Discussion

FusePert predicts transcriptional responses to untested targets, gene pairs and perturbations in held-out cellular contexts. It represents each gene in two roles, as a perturbation target and as an expression readout, by combining language-model embeddings of gene descriptions with four biological prior graphs. This single representation supports both a predictor of unseen perturbations and a map from targets to downstream programs. Across single-gene benchmarks, its most consistent gains were in predicting the greatest measured changes and in distinguishing the correct target from other perturbations. It also transferred to held-out cellular contexts and, when single-gene effects were incomplete, to gene pairs. The same representation yielded two complementary networks: a directed response network that links targets to readouts and an undirected functional network that groups genes with similar representations. Together, these networks connect perturbation targets to the transcriptional programs they are predicted to control.

A central goal of virtual-cell models is not only to reproduce observed responses but to generate new, testable hypotheses. FusePert relates prior biological knowledge to measurable transcriptional effects at two scales. For *NFE2*, attention ranked two fetal globin genes highly among existing neighbors with similar prior support. A separate knockdown supplied the sign and magnitude of their responses, consistent with previous evidence for a role of NFE2 in γ-globin transcription.^27^ At the level of gene programs, measured *PAM16* and *GRPEL1* perturbations reproduced the opposing responses of respiration and amino acid transport seen in training members of a mitochondrial import group. The network thus links a functional assignment to a specific expression phenotype. The RNA measurements leave open which intermediate steps connect a defect in protein import to these downstream changes.^33–35^

Several limitations qualify these results. All benchmarks used cultured cells, and testing generalization to primary human tissues will require perturbation data across cell types and donors. Most benchmarks assess mean expression changes, whereas FusePert is trained on single-cell counts, so whether it captures distributional shifts within a population remains open.

The approach may generalize to any entity having a language-model embedding of its description, a prior knowledge graph and two measurable roles. For a drug with known targets, a text embedding of its mechanism can combine with a network linking the drug to its target proteins, and expression changes under other treatments could help predict its transcriptional response. In cross-panel proteomics, a shared representation derived from protein descriptions and interaction networks could support both sample characterization and abundance prediction for unseen proteins.

The two gene roles connect a prediction for an untested target to measurable changes in specific transcripts and gene programs. For example, an unassayed member of the mitochondrial import group is predicted to reduce respiration gene expression and increase amino acid transport gene expression when perturbed. More generally, treating genes as both inputs and outputs turns existing perturbation screens into a self-supervised resource for annotating unassayed genes. Testing these predictions in primary tissues and other perturbation modalities is the next step.

## Methods

### Data description

We used public single-cell CRISPR screens in human cells to evaluate predictions for untested single-gene perturbations, held-out cellular contexts and untested gene pairs (**Supplementary Table S11**). After preprocessing, the 12 single-gene benchmarks ranged from 21,193 cells in the neuronal CRISPRa dataset to 414,694 cells in the H1 dataset, including control cells. Seven benchmarks used CRISPR interference (CRISPRi). Adamson et al. profiled K562 cells,^2^ Replogle et al. profiled K562 and RPE1 cells,^3^ and Nadig et al. profiled Jurkat and HepG2 cells.^4^ The Arc Virtual Cell Challenge provided CRISPRi profiles for H1 embryonic stem cells.^36^ Tian et al. profiled both CRISPRi and CRISPRa perturbations in neurons derived from induced pluripotent stem cells.^37^ We obtained both neuronal datasets from scPerturb.^38^ Four knockout benchmarks came from the Frangieh screen of 248 targets in patient-derived melanoma cells. We evaluated basal culture, interferon-γ exposure and T-cell co-culture separately and also evaluated the three conditions pooled.^5^ For gene pairs, we used the Norman K562 CRISPRa screen, which included 236 measured single- and double-perturbation conditions across 105 target genes.^6^

The Replogle K562 essential-gene screen also supplied the data for model development and gene network inference. We assessed the transcriptional response to NFE2 knockdown using the genome-wide K562 CRISPRi screen from the same study.^3^

### Data split and preprocessing

We split each single-gene benchmark by perturbation target, keeping all cells with the same target in one split. For the Replogle K562 essential-gene screen, we used the same split as GEARS and TxPert (733 training, 82 validation and 272 test targets).^10,11^ For H1 cells, we used the official Arc Virtual Cell Challenge split (150 training, 50 validation and 100 test targets).^36^ For the remaining ten benchmarks, we assigned approximately 67.5% of targets to training, 7.5% to validation and 25% to testing. We kept these assignments fixed across repeated fits.

We used 5,000 highly variable genes as readouts to encode control expression and evaluate predictions. We normalized each cell to 4,000 counts across these genes and applied a log1p transformation. We retained the raw counts to compute the negative binomial likelihood during training.

### Cross-context prediction settings

We evaluated transfer between K562, Jurkat, RPE1 and HepG2 cells and, in a separate analysis, between three melanoma culture conditions (basal culture, interferon-γ exposure and T-cell co-culture). Within each analysis, we held out one context at a time for testing and used perturbed cells only from the remaining contexts for training and validation. Control cells from all contexts, including the held-out context, contributed to count reconstruction during training. We selected 5,000 highly variable genes across all retained cells, including perturbed cells from the held-out context, using cellular context as the batch key. We evaluated one fit per method and held-out context (seed 2026).

### Paired perturbation prediction settings

We evaluated two holdout settings in the Norman K562 CRISPRa screen (**Fig. 5a**). In the combination holdout, we retained all 105 single-gene perturbations for training and split the 131 measured gene pairs among the training, validation and test sets. Both genes in each of the 31 test pairs had therefore been perturbed individually during training. In the gene holdout, we followed the GEARS procedure and excluded from training every single-gene or paired perturbation involving a selected subset of genes.^11^ We also held out some pairs formed entirely from the remaining genes. Of the 69 test pairs, 10 had neither gene perturbed individually during training (Seen-0), 43 had one (Seen-1) and 16 had both (Seen-2).

The additive baseline summed the two measured single-gene responses relative to control, substituting the mean training response for any constituent whose single-gene measurement was unavailable during training.

### Batch-matched control expression

Following TxPert, we matched each perturbed cell to controls from the same cellular context and experimental batch.^10^ The mean log-normalized expression of these controls served as the basal input for that cell. Because this input is a batch-level mean, all cells in a batch share the same basal state. We calculated the mean response (Δ) to each perturbation by subtracting each cell’s matched control profile from its log-normalized expression and averaging the differences across cells. We tested this control input strategy in an ablation study (**Fig. 3b**).

### FusePert architecture

Given a batch-matched control expression profile **x** and a set *T* of one or two target genes, FusePert predicts the post-perturbation expression profile **ŷ** (**Fig. 1a–c**). The cell encoder maps **x** to a basal cell state **u**_cell_. A graph fusion network combines gene text embeddings with biological prior graphs to learn a unified representation 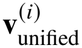 for each gene *i*. FusePert projects this representation into a perturbation target vector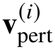 and an expression readout vector 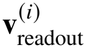. It sums the target vectors for the genes in *T* and passes the sum through a multilayer perceptron (MLP) to obtain the shift from the basal state.

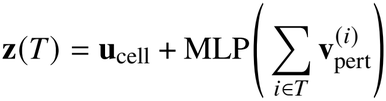

For each measured gene *j*, the decoder uses the scaled inner product of the perturbed state **z**(*T*) and the gene’s readout vector 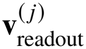 to compute the log expression rate.^19^

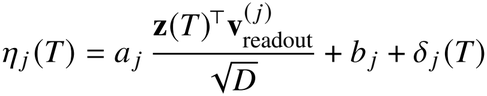

Here, *D* is the embedding dimension, *a*_*j*_ is a learned positive scale and *b*_*j*_ is a gene-specific bias. The direct-target correction *δ*_*j*_ (*T* ) is zero unless *j* is itself perturbed. For each measured target *j* ∈ *T*, we compute the direct-target correction as

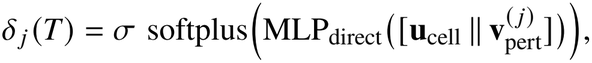

where ∥ denotes concatenation and MLP_direct_ has a 128-unit GELU hidden layer and a scalar output. We set σ = +1 for CRISPRa (Tian CRISPRa and Norman) and σ = −1 for CRISPRi and knockout.

We model the observed count *Y*_*j*_ for gene *j* using a negative binomial distribution,

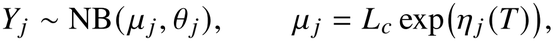

where *L*_*c*_ is the cell’s library size across the readout genes and *θ*_*j*_ is the learned gene-specific inverse dispersion. The corresponding prediction on the log-normalized scale is ŷ_*j*_ = log ( 1 + 4,000 exp(*η*_*j*_ (*T* ))).

### Basal cell state encoder

The cell encoder maps the batch-matched mean expression profile to a 128-dimensional basal state **u**_cell_. It uses a 512-unit hidden layer with layer normalization, a leaky ReLU (negative slope 0.01) and dropout of 0.2, followed by a 128-dimensional linear projection and layer normalization.

### Gene encoding by graph fusion

FusePert initializes gene representations from text embeddings and refines them with a multi-graph transformer. Two learned projections map each gene’s unified representation to a perturbation target vector and an expression readout vector (**Fig. 1c**).

#### Gene text embeddings

Advances in large language models have made it possible to encode the biological knowledge in curated gene descriptions as vectors that capture functional relationships between genes. GenePT showed that representations derived from NCBI gene summaries could match or outperform models pretrained on millions of single-cell expression profiles in classifying gene properties and cell types.^39^ FusePert applies principal component analysis (PCA) to the 4,096-dimensional Qwen3-Embedding-8B vectors to obtain a 512-dimensional input vector 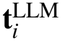for gene *i*. We obtained the precomputed Qwen embeddings from the MLGenX collection (**Supplementary Table S12**).^21^ A learned affine transformation followed by a GELU maps 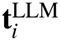to a 128-dimensional initial node state,

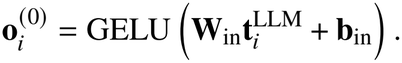

For a gene without a text embedding, we used a gene-specific trainable vector initialized to zero as its initial state.

#### Biological prior graph construction

The graph contained the readout genes and all perturbation targets, including held-out targets. Four sources provided evidence for connections between mapped human genes (**Supplementary Table S12**). We ranked STRING v12.0 protein associations by their combined evidence scores.^40^ For Gene Ontology (GO), we retained terms annotated to 2–500 genes and scored each pair by the Jaccard similarity of its annotation sets.^41^ For DepMap, we retained genes with Chronos gene-effect estimates in at least 80% of cell models, imputed missing values with the gene median and calculated cosine similarity between standardized gene-effect profiles across cell models.^42^ For JUMP CRISPR, we calculated cosine similarity between consensus morphological profiles of phenotypically active gene knockouts.^43^

Within each source, we retained an undirected edge if either gene ranked the other among its top 20 neighbors. For GO, DepMap and JUMP, we also required a similarity of at least 0.1. We combined the four prior graphs into a provenance-preserving union graph. Each gene pair retained in at least one prior graph appeared as a single undirected edge, with four binary indicators recording which sources supported it. We represented each connection in both directions and added a self-loop at each gene.

#### Multi-graph transformer

The transformer updates each gene’s representation by attending to its neighbors in the provenance-preserving union graph.^10,20^ Each attention head scores a connection using both the current representations of the two genes and the prior sources that support the connection. Four successive layers, each with four heads, propagate information across the same graph. At layer *l*, we normalize the incoming 128-dimensional state of gene *i* before computing attention,

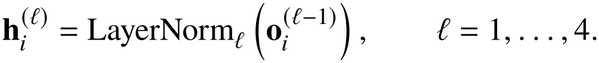

Omitting layer and head indices, we write the query, key and value projections for a message from neighbor *j* to gene *i* as

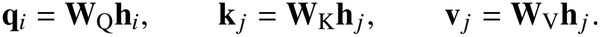

The three projections map the input states to 32 dimensions and are shared across prior sources within each head.

Let *G* denote the set of input prior graphs. For an edge supported by *m* prior sources, the normalized indicator *p*_*ij,r*_ equals 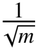for each supporting source *r* and zero otherwise. Each head in each layer learns a weight vector **w**_*r*_ and a scalar bias *β*_*r*_ for each prior source. The corresponding edge vector and bias are

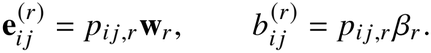

For a prior edge from gene *j* to gene *i*, each supporting source contributes a term that depends on the query of gene *i*, the key of gene *j* and the learned parameters for that source. Adding these terms to a source-independent baseline gives the attention score *s*_*ij*_ (**Fig. 1c**).

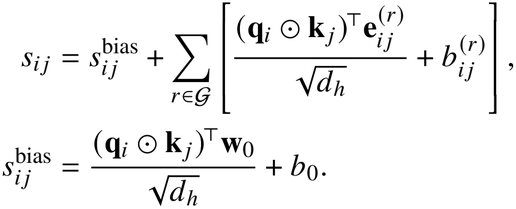

Here, ⊙ denotes elementwise multiplication and *d*_*h*_ = 32 is the head dimension. The baseline score depends on the query and key through a learned vector **w**_0_ and a scalar intercept *b*_0_, both shared across sources within the head.

For each gene *i*, we apply softmax to the attention scores over its neighborhood *N*_*i*_ and use the resulting weights to aggregate the value vectors **v**_*j*_ .

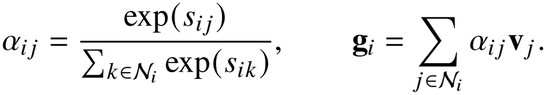

The weighted sum **g**_*i*_ is the 32-dimensional output of one attention head for gene *i*. The layer concatenates the four head outputs, applies a linear projection and adds the result to its 128-dimensional input. We apply layer normalization followed by a feedforward network with a 512-unit GELU hidden layer, then add the result to the pre-normalization state to obtain the layer output 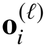 . We used dropout of 0.1 on the initial node states, attention weights and outputs, and feedforward activations and outputs.

Applying layer normalization to the final transformer output **o**_*i*_ gives the unified gene representation 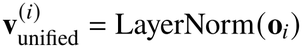.

#### Perturbation target and readout projections

From the unified representation, FusePert learns one projection to encode the gene when it is perturbed and another to decode its expression when it is measured as a readout (**Fig. 1c**),

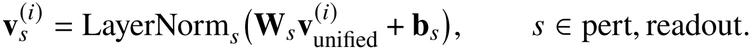

We initialized both projection matrices to the identity and both biases to zero. Each projection has its own layer normalization parameters.

### Loss function

We minimized the following loss

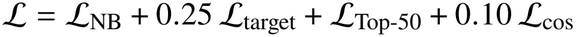

We evaluated the negative binomial likelihood of raw counts *Y*_*cj*_ for all cells *c* in a minibatch, including controls, and all output genes *j* .

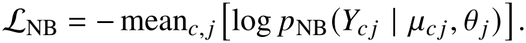

For each cell *c* with at least one measured target, we applied the smooth L1 loss *ρ* with *β* = 1 to the difference between predicted and observed log-normalized expression for each measured target *j* ∈ *T*_*c*_ .

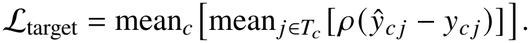

For each perturbed cell *c*, we compared its predicted change from the batch-matched control, 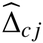, with the mean observed change for the same perturbation, 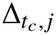 . The Top-50 loss uses the set 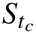of 50 readouts with the largest absolute mean observed changes for perturbation *t*_*c*_ .

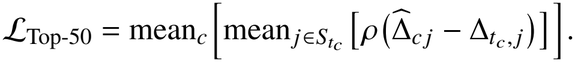

For response direction, we used the centered cosine similarity, equivalent to the Pearson correlation corr_*j*_ across all readouts. We included cells for which both profiles had nonzero variance.

### Model training

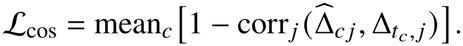

We trained FusePert with AdamW. The learning rate increased linearly from 10^−5^ to 10^−3^ over the first 10% of scheduled training steps and then followed a cosine decay schedule to 10^−5^. For single-gene benchmarks, we used batches of 512 cells and trained for up to 100 epochs, with a 20-epoch early-stopping patience period beginning after epoch 60. For paired perturbations, we used batches of 128 cells and trained for 200 epochs without early stopping. In both settings, we selected the checkpoint with the highest Pearson Δ on the validation set.

### Baselines

We compared FusePert with eight comparator configurations: FusePert-2G, TxPert-2G, GEARS, scLAMBDA, Scouter, scGPT, the perturbed-mean baseline and the Ahlmann-Eltze linear model. All methods used the same target splits, readouts and control strategy; coverage is reported in **Supplementary Table S1**. Versions, hyperparameters and implementation sources are in **Supplementary Note 2**.

### Evaluation metrics

For each test perturbation, we averaged the predicted and measured expression profiles across cells and subtracted the same matched control mean from each centroid. Pearson Δ is the Pearson correlation between the resulting response vectors across readout genes. Pearson Δ Top-50 restricts the correlation to the 50 genes with the largest measured absolute changes.

We assessed perturbation specificity with Systema centroid accuracy (CA).^17^ Let d(*t,u*) be the Euclidean distance across readouts between the predicted expression centroid for perturbation *t* and the measured centroid for candidate *u*. The K candidates comprise all measured perturbations in the reference context across splits, including the correct match t. The per-target score is

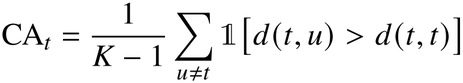

For each perturbation, we defined the predicted responsive set as genes with an absolute predicted change of at least 0.10 log-normalized units and the measured responsive set as genes with an absolute measured change of at least 0.10 log-normalized units. A gene was a signed match if it belonged to both sets and its predicted and measured changes had the same sign. Let P and R denote the predicted and measured responsive gene sets, respectively, and M the set of signed matches. We computed F1 as 2|M| / (|P| + |R|) and the signed Jaccard index as |M| / (|P| + |R| − |M|). For each perturbation, we computed F1 and Jaccard and reported the median across the 1,057 perturbations. For AUROC, we ranked genes by absolute predicted change, used the measured responsive set as ground truth, and reported the median AUROC across perturbations.

### Ablation studies

We refitted each K562 configuration with five seeds (2026–2030) and evaluated predictions for the same 272 held-out targets (**Fig. 3b–f, Supplementary Fig. S2c–g** and **Supplementary Table S2**). To test graph fusion, we replaced the multi-graph transformer with a two-layer MLP. The trainable-embedding variant replaced Qwen inputs with randomly initialized 512-dimensional vectors optimized jointly. The MLP-decoder variant replaced the readout projection and inner-product decoder with a two-layer MLP. We varied individual loss terms and replaced the batch-mean control input with a single control cell from the same batch or from the full control pool.

We also compared gene features (GenePT, Llama, KaLM, ProtT5, ESM-2 and fixed random vectors; all reduced to 512 dimensions by PCA), permuted Qwen vectors among 10–100% of genes, tested prior-graph subsets with an added co-expression or ESM-2 similarity graph, and rewired 10–100% of edges within each prior. Training target coverage was varied from 5% to 100%; at 5–80%, subset seeds 101–105 were paired with training seeds 2026–2030, and at 100% all five fits used the complete training set. All comparisons used the same split and test targets.

### *In silico* prediction of unmeasured pairs

We fitted a separate model to all 236 measured Norman conditions. We predicted expression using the same 300 control cells sampled with replacement (seed 42), averaged predictions over controls and obtained one profile per condition (5,565 profiles). We performed PCA on the 5,565 profiles without scaling genes, retained 30 components, built a 15-nearest-neighbor graph with cosine distance and applied Leiden clustering at resolution 1 (seed 42), giving 32 clusters (**Supplementary Note 4**).

For each cluster, we ranked increases and decreases in mean predicted expression relative to the shared control mean, retained up to 100 genes per direction with |Δ| ≥ 0.05, and tested GO Biological Process, MSigDB Hallmark and Reactome sets^44^ with 10–500 represented members by one-sided hypergeometric tests against the 5,000 readouts; Benjamini–Hochberg correction covered 565,760 tests.^45^ We reported terms with adjusted P < 0.05 and at least three overlapping genes.

### NFE2 knockdown analysis

We tested NFE2 neighbors in the genome-wide K562 CRISPRi screen: 145 NFE2-knockdown cells and 31,163 controls in 108 matched GEM groups. Counts were normalized to 10,000 per cell and log1p-transformed. Within each group, we subtracted the mean control profile from the mean knockdown profile and combined differences across groups in proportion to their numbers of knockdown cells. Program scores standardized each gene against controls, averaged within the program and scaled to the control standard deviation. We estimated 95% confidence intervals from 4,000 bootstrap resamples of GEM groups and two-sided P values from 4,999 within-group permutations, with Benjamini–Hochberg correction across 49 tests (40 genes, seven programs and two program contrasts).^45^

### Response and functional networks

FusePert-resp scores a target–readout pair by the cosine between the target-induced shift *f* (*s*_*i*_) = MLP(*v*_pert_(*i*)) and the readout vector *d*_*j*_ ; the sign preserves the predicted direction and the magnitude ranks responders. FusePert-func scores a gene pair by the cosine between centered unified representations and is symmetric.

We compared both networks with 11 methods fitted to K562 data (**Fig. 7b, c** and **Supplementary Fig. S7**). Response-gene recovery used the 50 strongest measured |Δ| responses for each of 268 held-out K562 perturbations on the common network coverage (268 of the 272 test targets; **Supplementary Table S11**) and the KnockTF 2.0 reference (121 experiments, 102 factors; **Supplementary Table S6**). Functional associations used CORUM v5.3 co-complex pairs (21,915 positives among 14,674,653 eligible pairs). TF binding used the BEELINE human non-specific ChIP-seq reference (158 factors in the common comparison, 329 in the extended analysis). We report average precision, AUROC, precision@50 and early precision; for directed methods we used the larger of the two directional scores for an unordered pair (**Supplementary Note 3**).

To test transfer, we restricted the Jurkat networks to shared genes, selected up to 20 neighbors per gene by positive functional similarity or by response magnitude, kept a connection if either endpoint selected it, and added the resulting functional graph, response graph or both to the four K562 priors; each configuration used five K562 fits.

### Perturbation groups and functional modules

We grouped perturbations by the shifts they induce: each gene was connected to up to 15 neighbors by positive cosine similarity between single-gene perturbation shifts. Functional modules used cosine similarity between centered unified gene vectors with up to 30 neighbors. Leiden clustering^23^ of each weighted graph at resolution 3 gave 43 perturbation groups (5,653 genes) and 33 functional modules (5,632 genes); 21 genes fell outside the functional network. Annotations used one-sided hypergeometric tests against the corresponding gene universe, at least three overlapping genes and Benjamini–Hochberg correction within each library; enrichment themes defined six programs (**Supplementary Note 5**).

The group–module score averaged signed FusePert-resp scores from a group’s targets to the module readouts, excluding the target itself, and then averaged across targets with equal weight. For **Fig. 7e**, we subtracted row and column means and added back the grand mean; **Fig. 7h** uses the original scores. Expression changes were measured for assayed targets and predicted (difference with and without perturbation) for unassayed targets; we averaged within modules and groups and compared with network scores by Spearman correlation.

G9 and G37 were selected from enriched groups containing training, held-out and unassayed targets using response magnitude and agreement with network scores in training data. For each held-out target, we correlated its measured profile across the 33 modules with the mean training profile of its own group and with each of 37 alternative group profiles (**Supplementary Fig. S9e**).

## Data availability

The original screens are available through the accessions and public resources in **Supplementary Table S11**, including GSE90546, GSE264667, Replogle Figshare record 20029387, scPerturb and the Arc Virtual Cell Challenge. **Supplementary Table S12** identifies the external graph, embedding, pathway and network resources. **Supplementary Table S6** lists the original GEO and ENCODE accessions for the KnockTF K562 experiments screened. Source Data accompany **Figs. 2–7** and their supplementary figures. **Supplementary Tables S1–S12** report benchmark coverage, the experimental cohorts, condition and gene assignments, annotations, enrichment and resource provenance.

## Author contributions

K.D. and S.Z. conceived this project. K.D. developed and implemented the FusePert algorithm. K.D. and S.Z. validated the methods and wrote the manuscript. All authors read and approved the final manuscript.

