## Supplementary Materials for "FusePert predicts transcriptional responses by integrating gene descriptions, prior knowledge graphs and expression profiles"

[*]Correspondence: dongkangning@ruc.edu.cn; zsh@amss.ac.cn.

### Supplementary Notes

The five notes describe the attention and decoder equations, prediction baselines, network benchmarks, Norman perturbation landscape and K562 gene groups. Citation numbers throughout the supplement follow the main manuscript.

#### Supplementary Note 1 | Derivations for attention margins and response networks

##### 1.1 From a prior edge to its relative attention

Consider a single head in one layer. Let u be the query–key elementwise product for the message from gene j to gene i, divided by the square root of the head dimension. Each source r contributes its normalized indicator $p_r$ ($1/\sqrt{m}$ for one of m supporting sources), its vector projection $w_r$ and its scalar coefficient $v_r$. The pre-softmax logit separates into a baseline and individual source terms.

$$\ell_{ij} = c_0(i,j) + \sum_r c_r(i,j), \quad c_r(i,j) = p_r(u^{\mathrm{T}} w_r + v_r)$$

The baseline includes the intercepts of both projections and can vary with the gene pair. Let C contain the neighbors of i other than j. Subtracting the mean over C gives the neighborhood relative attention margin M. Because softmax uses the same denominator for all neighbors, the difference is identical on the log-attention scale (α is the attention weight).

$$M_{ij} = \ell_{ij} - \mathrm{mean}_{k \in C}\, \ell_{ik} = \log \alpha_{ij} - \mathrm{mean}_{k \in C} \log \alpha_{ik}$$

M is the log ratio of the selected weight to the geometric mean of competing weights. Each source contributes its own difference from the competitor mean. In **Fig. 6a**, the STRING contribution is $1.2 - (0.6 + 0.8)/2 = 0.5$. A source absent on the selected edge can still contribute through its competitors. Self-loops have a separate channel and contribute to the full contrast. The identity holds before averaging heads, directions or layers. Earlier layers have already combined the priors in the gene states. A positive margin therefore means that an edge receives more attention than the geometric mean of its competitors. Its sign does not indicate activation or repression.

**Aggregation of edge margins.** For a non-self edge, the comparison set includes the self-loop. We computed a margin for each score component using the same competitors. The baseline, prior-source and self-loop margins sum to the total. For each undirected connection, we averaged margins across attention heads and the two message directions. To summarize each source within a layer, we averaged the absolute component margins over non-self edges (**Fig. 6b**). For **Fig. 6c**, we averaged signed total margins across the four layers, ranked non-self edges within each fit and averaged their percentile ranks over five fits. For the illustrated subnetworks and NFE2 neighbors, we used the five-fit mean signed margin (**Fig. 6d–f** and **Supplementary Figs. S5** and **S6**).

#### 1.2 How the response network follows from the decoder

Compare the predicted expression of gene j with and without perturbation of gene i at the same basal state. For a distinct readout j, the direct-target term vanishes, and the basal state and gene bias cancel. Before rate clipping, the resulting change in fitted log rate is

$$\eta_j(\{i\}) - \eta_j(\emptyset) = a_j \frac{f(s_{\mathrm{i}})^{\mathrm{T}} d_j}{\sqrt{D}}$$

Here $f(s_i)$ is the perturbation-induced shift for target i, $d_j$ is the readout vector and $a_j$ is positive. The cosine of $f(s_i)$ and $d_j$ defines FusePert-resp. It preserves the sign of the fitted log-rate change while removing the gene scale and vector lengths. Interchanging the genes changes both roles and can change the score. FusePert-func compares centered unified gene representations and is symmetric. This log-rate identity compares two outputs of the same fitted decoder. A change relative to measured controls also includes any difference between the predicted basal expression and the measured reference. The implementation clips log rates to [−15, 5] before exponentiation. Saturation can therefore map distinct log rates to the same reported expression.

For a pair, f acts on the sum of the target vectors. Its latent departure from adding two individual shifts is $f(s_i + s_k) - f(s_i) - f(s_k)$. The experimental residual in **Fig. 5** is calculated after decoding on the expression scale and uses measured single effects.

#### 1.3 Pair departure and additivity residual

For targets A and B and readout j, the measured interaction residual was $R_{AB,j} = \Delta_{AB,j} - \Delta_{A,j} - \Delta_{B,j}$. For the predicted residual, we replaced only the double-perturbation response with its prediction. We ranked pairs within each Seen stratum by the mean squared measured residual across readouts and retained the strongest quarter or half, rounding up. For each selected pair, we correlated the predicted and measured residuals across the 50 genes with the largest absolute measured residuals. Both pair and readout selection used test measurements (**Fig. 5b–d** and **Supplementary Fig. S4**). The 69 gene-holdout pairs comprised 10 Seen-0, 43 Seen-1 and 16 Seen-2 pairs. The upper quartile contained 3, 11 and 4 pairs, respectively, and the upper half contained 5, 22 and 8. These correlations describe recovery conditional on measured interaction strength.

**Related: Figs. 5b–d**, **6a–f** and **7a**, and **Supplementary Figs. S4–S6**.

### Supplementary Note 2 | Baselines for perturbation-response prediction

**Single-gene perturbations.** We compared FusePert with eight comparator configurations across the 12 benchmarks (**Fig. 2a**). Each method used the same target split and evaluation readouts. **Fig. 2a** uses the targets available for each method. The head-to-head comparisons in **Fig. 2b, c** restrict the analysis to shared targets. **Supplementary Table S1** reports coverage by method and dataset.

**Graph-based models.** FusePert-2G retained the FusePert architecture and used only STRING and GO. TxPert-2G used the publicly available STRING and GO graphs supplied with TxPert.[10] Its graph network had four layers, and we trained it for up to 50 epochs with batches of 64. GEARS (version 0.1.2) used its GO-based perturbation graph and a hidden dimension of 64, with 20 training epochs and batches of 32.[11]

**Models with pretrained embeddings.** We trained scLAMBDA with its supplied 3,072-dimensional gene embeddings for 200 epochs with batches of 500.[13] Scouter (version 0.1.10) used 1,536-dimensional GenePT V2 embeddings, batches of 256 and a learning rate of 0.001, with a maximum of 40 epochs and an early-stopping patience of five epochs.[12] We fine-tuned the pretrained human scGPT checkpoint with batches of 64 and a learning rate of 0.0001 for up to 15 epochs, with a patience of ten epochs.[15] For single-gene prediction, GEARS and Scouter used their native training and validation pairs and a batch-matched control cell at test time. scGPT used batch-matched control cells throughout.

**Mean and linear baselines.** The perturbed-mean baseline assigned each query the equally weighted mean of the training perturbation centroids, calculated within context for the pooled Frangieh benchmark. For the Ahlmann-Eltze linear model,[9] we applied PCA to training expression centroids, including the control centroid. We used the gene scores for the targets as perturbation features, retained up to ten components and fitted ridge regression with a penalty of 0.1. When a target lacked a usable PCA feature, the linear model used the training mean. Each deterministic method contributed one prediction per query.

**Cross-context prediction.** We compared FusePert with TxPert-2G, scLAMBDA, GEARS, Scouter and scGPT in each of the seven holdouts (**Fig. 4a**). Perturbed cells used to fit model parameters came only from source contexts. The 5,000 readouts were selected across contexts, including perturbed cells from the held-out context. Each holdout used one fit per method (seed 2026). GEARS, scLAMBDA, TxPert-2G and scGPT could use held-out controls during training. Scouter used source-context pairs for training and held-out controls for prediction. We used the shared scLAMBDA model across contexts. For scGPT and TxPert-2G, checkpoint selection used source-validation Pearson $\Delta$. In the direct-transfer comparison (**Fig. 4d**), the prediction for a K562 target was its measured expression change in the source cell line.

**Paired perturbations.** We evaluated the same five learned comparators under both Norman holdouts and included an additive baseline (**Fig. 5a**). It summed the two single-gene changes relative to control, substituting the mean training perturbation effect for each constituent whose single-gene measurement was unavailable during training. In the separate interaction analysis (**Fig. 5b–d**), both measured single-gene effects supplied the common reference for calculating residuals after prediction.

**Related: Figs. 2**, **4** and **5a**; **Supplementary Tables S1** and **S12**.

### Supplementary Note 3 | Evaluation of inferred gene networks

**Comparison design.** We compared the two FusePert networks with 11 methods fitted to K562 data (**Fig. 7b, c** and **Supplementary Fig. S7**). Eight methods produced gene-pair scores for the response, protein-complex and transcription factor (TF) binding benchmarks. Three additional methods scored TF–target edges in the 158-factor binding benchmark.

**Supplementary Table S12** records software releases, implementation sources and code identifiers where available.

**Expression-based associations.** We ranked gene pairs by the absolute Pearson correlation of their expression profiles across training cells. CS-CORE (version 1.0.0) estimated latent gene correlations from training counts by iteratively reweighted least squares. We ranked these associations by absolute correlation.

**Methods using perturbation labels.** DCD-FG used the CausalBench implementation (version 1.1.2) with a low-rank multilayer perceptron and ten modules. We used its continuous source-to-target scores. For GPO-VAE, we used the network from the full model. We fitted PACER (version 0.1.0) with its JAX implementation and PSGRN with a vectorized adapter of the public implementation. For SDCD (version 0.1.4), we used continuous adjacency scores from the two-stage nonlinear model before thresholding. For SparseRC, we ranked edges by the absolute linear weights fitted to intervention-masked residuals.

**TF-restricted methods.** GRNBoost2 (Arboreto 0.1.6) used gradient boosting with predictors restricted to the human TF list. CellOracle used bagged ridge regression with TF predictors and allowed candidate edges without motif filtering. Inferelator (version 0.6.4) used Bayesian best subset regression with context likelihood of relatedness, with TF activity estimation disabled and no prior edge matrix. These three methods used expression data without perturbation labels.

**Response-gene references.** We evaluated response-gene rankings against the 50 strongest measured $|\Delta|$ responses for each of 268 held-out K562 perturbations (268 of the 272 test targets) in the common evaluation set and against external KnockTF 2.0 experiments.[29] For each human K562 experiment, we checked the transcription factor or cofactor label against its differential-expression profile, mapped genes to the 5,000 readouts and retained the first 50 non-self genes in the published order. Of 205 catalogue records, 10 had discordant factor labels, 71 lacked an unambiguous model factor and three had insufficient network coverage. The remaining 121 experiments covered 102 factors. Restriction to shared scored genes left 47–50 positives per experiment (**Supplementary Table S6**).

**Functional and binding references.** For functional associations, we labeled a pair positive when its genes shared membership in a human CORUM v5.3 protein complex.[30] There were 21,915 positives among 14,674,653 eligible unordered pairs. For directed methods, we used the larger of the two directional association scores for an unordered pair. To assess transcription factor binding, we used the BEELINE human non-specific ChIP-seq reference, with 158 factors in the common comparison and 329 in the extended analysis.[31] We computed average precision across all pairs for CORUM and separately by perturbation or factor for the other references. For KnockTF, we averaged experiment scores within each factor before averaging across factors. **Supplementary Fig. S7** also reports AUROC, precision among the first 50 predictions and early precision. Given K reference positives, early precision is the fraction of positives among the first max(1, floor(K/4)) predictions.

**Transfer of Jurkat networks to K562.** We tested whether the inferred Jurkat networks could provide additional priors for predicting K562 responses. After restricting both networks to shared genes, we selected up to 20 non-self neighbors per gene by positive functional similarity or by the magnitude of the directed response score. We retained a connection if either endpoint selected it. We added the resulting binary functional graph, response graph or both to the four original K562 priors and evaluated five K562 fits per configuration.

**Related: Fig. 7b–d**, **Supplementary Fig. S7** and **Supplementary Tables S6** and **S12**.

### Supplementary Note 4 | Norman landscape: clustering, annotation and enrichment

**Prediction and clustering.** We fitted a separate FusePert model to all 236 measured Norman conditions. For each of 105 single-gene perturbations and 5,460 unordered gene pairs, we predicted expression using the same 300 control cells sampled with replacement (seed 42). We averaged the predictions over controls to obtain one profile per condition. We performed PCA on the 5,565 mean profiles without scaling genes to unit variance and retained 30 components. We built a 15-nearest-neighbor graph using cosine distance and applied Leiden clustering at resolution 1 with seed 42.[23] Subsequent analyses used expression values and membership in the 32 clusters (**Supplementary Table S4**).

**Reference labels and candidate erythroid groups.** We annotated clusters using the Norman reference programs.[6] A program qualified when at least two measured conditions in the cluster carried that label. We assigned the most frequent qualifying label, marked ties as mixed and left clusters without a qualifying program unannotated. We separately examined the nine clusters highlighted as candidate erythroid groups in the landscape (C7, C12, C14, C16, C17, C24, C25, C29 and C30). **Supplementary Table S4** records the transferred label and candidate status separately.

**Cluster response genes and enrichment.** For each cluster, we ranked increases and decreases in mean predicted expression relative to the shared control mean. We retained up to 100 genes per direction with $|\Delta| \geq 0.05$. We tested GO Biological Process, MSigDB Hallmark and Reactome sets with 10–500 represented members for enrichment using one-sided hypergeometric tests against the 5,000 readouts.[44] Benjamini–Hochberg correction covered 565,760 tests, including all 32 clusters, the predicted and measured comparisons to control or the remaining clusters, both response directions and the three libraries.[45] We reported terms with adjusted $P < 0.05$ and at least three overlapping genes. **Fig. 5f** shows the five highest-ranked GO Biological Process terms for genes downregulated in C6 and genes upregulated in C18 (**Supplementary Table S5**).

**Erythroid marker expression.** Across the nine candidate erythroid clusters, we compared 12 markers (HBZ, HBG1, HBG2, HBA1, HBA2, HBD, GYPA, GYPB, ALAS2, SLC25A37, FECH and BLVRB) on a common expression scale. For each marker, we used the mean and standard deviation across the 5,565 predicted conditions to standardize both predictions and measurements. We compared C17 with the equally weighted mean of the other eight clusters. Measured profiles in this comparison came from conditions included in the full fit. The measured C17 profiles therefore assess agreement within the fitted screen. The unmeasured pairs remain predictions.

**Related: Fig. 5e, f**; **Supplementary Fig. S4**; **Supplementary Tables S4** and **S5**.

### Supplementary Note 5 | K562 perturbation groups and functional modules

**Clustering and annotation.** To group perturbations by the shifts they induce, we connected each gene to up to 15 neighbors by positive cosine similarity between their single-gene perturbation-induced shifts. For functional modules, we used cosine similarity between centered unified gene vectors and up to 30 neighbors. Leiden clustering of each weighted graph at resolution 3 yielded 43 perturbation groups covering 5,653 genes and 33 functional modules covering 5,632 genes.[23] We tested annotations by one-sided hypergeometric tests against the corresponding gene universe, required at least three overlapping genes, and applied Benjamini–Hochberg correction within each library. Enrichment themes across modules defined six broader programs (**Supplementary Figs. S8** and **S9b, c**, **Supplementary Tables S7–S10**).

**Group–module scores and expression changes.** To score the association of a perturbation group with a module, we first averaged the signed FusePert-resp scores from one target to the eligible module readouts, excluding the target itself. We then averaged across targets with equal weight. For display in **Fig. 7e**, we subtracted the row and column means from each entry and added back the grand mean. We used the original scores for comparison with expression in **Fig. 7h**. For assayed targets, we measured expression changes relative to matched controls. For unassayed targets, we used the difference between model predictions with and without perturbation. We averaged expression changes within modules and target groups and compared these averages with the network scores by Spearman correlation. The held-out comparison used measured responses for 1,155 group–module pairs. The 1,419 pairs in the unassayed comparison use two quantities derived from the fitted model.

**Held-out profiles in selected groups.** We selected G9 and G37 from enriched groups containing training, held-out and unassayed targets using response magnitudes and agreement with network scores in the training data. For each held-out target in these groups, we correlated its measured profile across the 33 modules with the mean measured training profile of its own group and with each of 37 alternative group profiles (**Supplementary Fig. S9e**). **Fig. 7j** illustrates the mitochondrial protein import annotation in G9.

**Related: Fig. 7e–j**; **Supplementary Figs. S8** and **S9**; **Supplementary Tables S7–S10**.

### Supplementary Figures


**Fig. S1**. Prediction stability, response-gene recovery and perturbation retrieval. (Related to **Fig. 2**)

**Fig. S2**. Training perturbation coverage and K562 ablations. (Related to **Fig. 3**)

**Fig. S3**. Cross-context prediction of perturbation responses. (Related to **Fig. 4**)

**Fig. S4**. Non-additive perturbation responses and candidate erythroid clusters. (Related to **Fig. 5**)

**Fig. S5**. Source contributions and subnetwork reweighting across training seeds. (Related to **Fig. 6**)

**Fig. S6**. NFE2 prior neighborhood and knockdown responses. (Related to **Fig. 6**)

**Fig. S7**. Network reconstruction benchmarks. (Related to Fig. 7)

**Fig. S8**. Perturbation groups and gene programs in K562. (Related to **Fig. 7**)

**Fig. S9**. Perturbation groups, gene modules and held-out responses. (Related to **Fig. 7**)

### Supplementary Tables

**Table S1**. Evaluated test perturbations by dataset and method. (Related to **Fig. 2**)

**Table S2**. K562 ablation configurations. (Related to **Fig. 3**)

**Table S3**. Hallmark pathways and readout gene membership in held-out K562. (Related to **Fig. 4**)

**Table S4**. Perturbation conditions and cluster membership in the Norman landscape. (Related to **Fig. 5**)

**Table S5**. Cluster response genes and pathway enrichment in the Norman dataset. (Related to **Fig. 5**)

**Table S6**. KnockTF 2.0 experiments curated for the K562 response benchmark. (Related to **Fig. 7**)

**Table S7**. Gene membership in K562 perturbation groups and functional modules. (Related to **Fig. 7**)

**Table S8**. Functional annotation of K562 perturbation groups. (Related to **Fig. 7**)

**Table S9**. Functional annotation of K562 gene modules. (Related to **Fig. 7**)

**Table S10**. Top enriched terms for K562 perturbation groups and functional modules. (Related to **Fig. 7**)

**Table S11**. Perturbation datasets used in this study. (Related to Figs. 2–7)

**Table S12**. External resources and network comparison methods. (Related to **Figs. 1–7**)

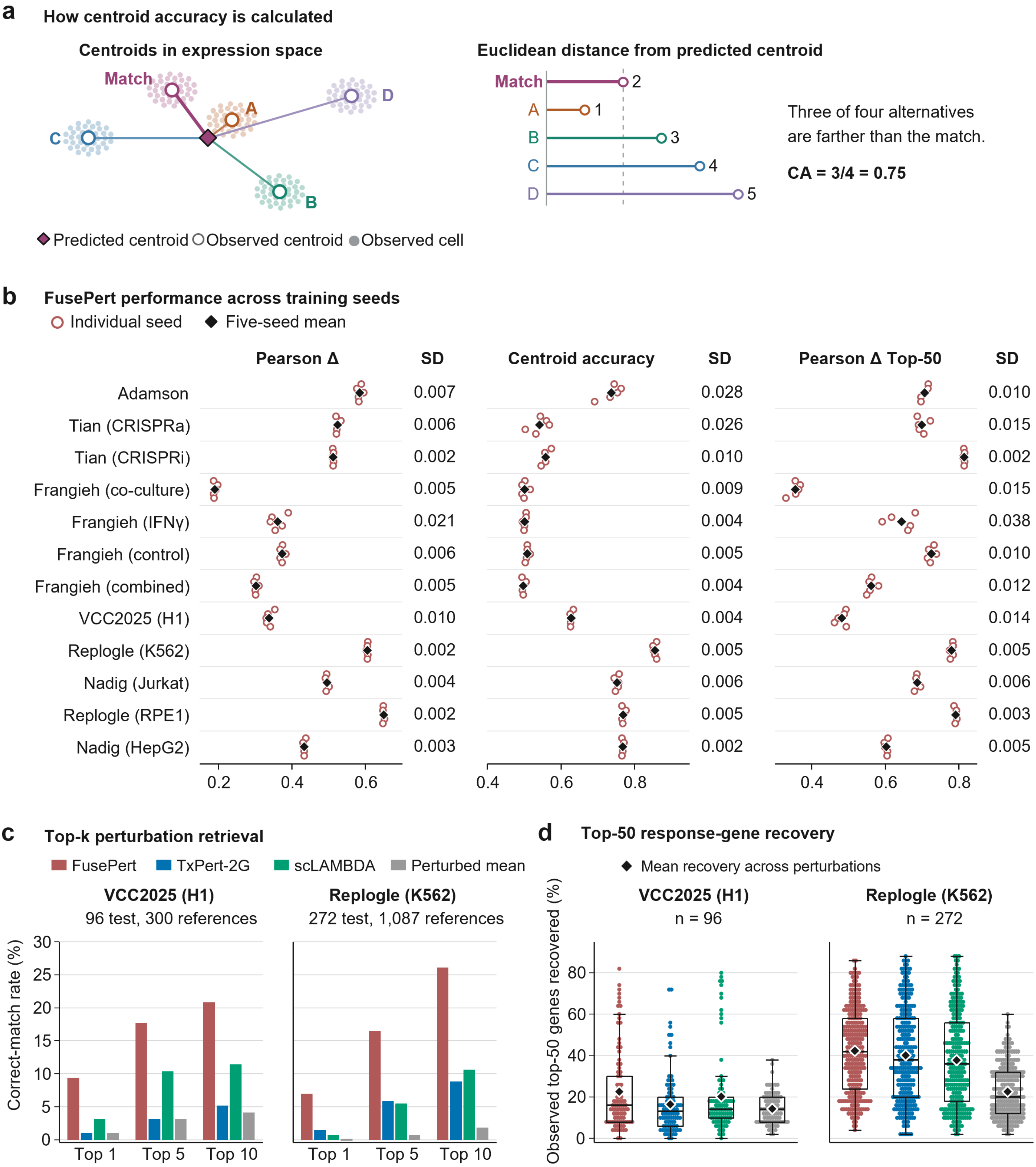

a
How centroid accuracy is calculated
Centroids in expression space
Match
A
D
C
B
Predicted centroid
Observed centroid
Observed cell
Euclidean distance from predicted centroid
Match 2
A 1
B 3
C 4
D 5
Three of four alternatives are farther than the match.
CA = 3/4 = 0.75
b
FusePert performance across training seeds
Individual seed
Five-seed mean
Pearson Δ | SD | Centroid accuracy | SD | Pearson Δ Top-50 | SD
Adamson 0.007 0.028 0.010
Tian (CRISPRa) 0.006 0.026 0.015
Tian (CRISPRi) 0.002 0.010 0.002
Frangieh (co-culture) 0.005 0.009 0.015
Frangieh (IFNγ) 0.021 0.004 0.038
Frangieh (control) 0.006 0.005 0.010
Frangieh (combined) 0.005 0.004 0.012
VCC2025 (H1) 0.010 0.004 0.014
Replogle (K562) 0.002 0.005 0.005
Nadig (Jurkat) 0.004 0.006 0.006
Replogle (RPE1) 0.002 0.005 0.003
Nadig (HepG2) 0.003 0.002 0.005
0.2 0.4 0.6
0.4 0.6 0.8
0.4 0.6 0.8
c
Top-k perturbation retrieval
FusePert
TxPert-2G
scLAMBDA
Perturbed mean
VCC2025 (H1)
96 test, 300 references
Replogle (K562)
272 test, 1,087 references
Correct-match rate (%)
30
25
20
15
10
5
0
Top 1 Top 5 Top 10
Top 1 Top 5 Top 10
d
Top-50 response-gene recovery
Mean recovery across perturbations
VCC2025 (H1)
n = 96
Replogle (K562)
n = 272
Observed top-50 genes recovered (%)
80
60
40
20
0

**Fig. S1. Prediction stability, response-gene recovery and perturbation retrieval.**
(Related to Fig. 2)

**a,** Illustration of centroid accuracy (CA), following Systema, Fig. 5a.[17] Three of the four alternative measured centroids are farther from the prediction than the correct centroid, giving CA = 0.75.

**b,** Variation in Pearson $\Delta$, Pearson $\Delta$ Top-50 and CA across five training seeds on 12 benchmarks. Points show individual fits; diamonds show means and SD denotes the sample standard deviation.

**c,** Retrieval of the correct perturbation among the nearest 1, 5 or 10 measured profiles. Bars give the percentage of correct matches among 96 H1 queries against 300 references and 272 K562 queries against 1,087 references. The H1 retrieval cohort contains 96 targets shared across the compared methods. The two-method scatterplot in Fig. 2b includes 97. Distances use all 5,000 readouts, with ties assigned the least favorable rank.

**d,** Overlap between the 50 largest predicted and measured responses, ranked by absolute change across 5,000 genes. Points show individual perturbations and diamonds show mean recovery. Boxes span the interquartile range (IQR), center lines mark medians and whiskers extend to the most extreme values within 1.5 × IQR. Panels c and d use the same queries and seed 2026.

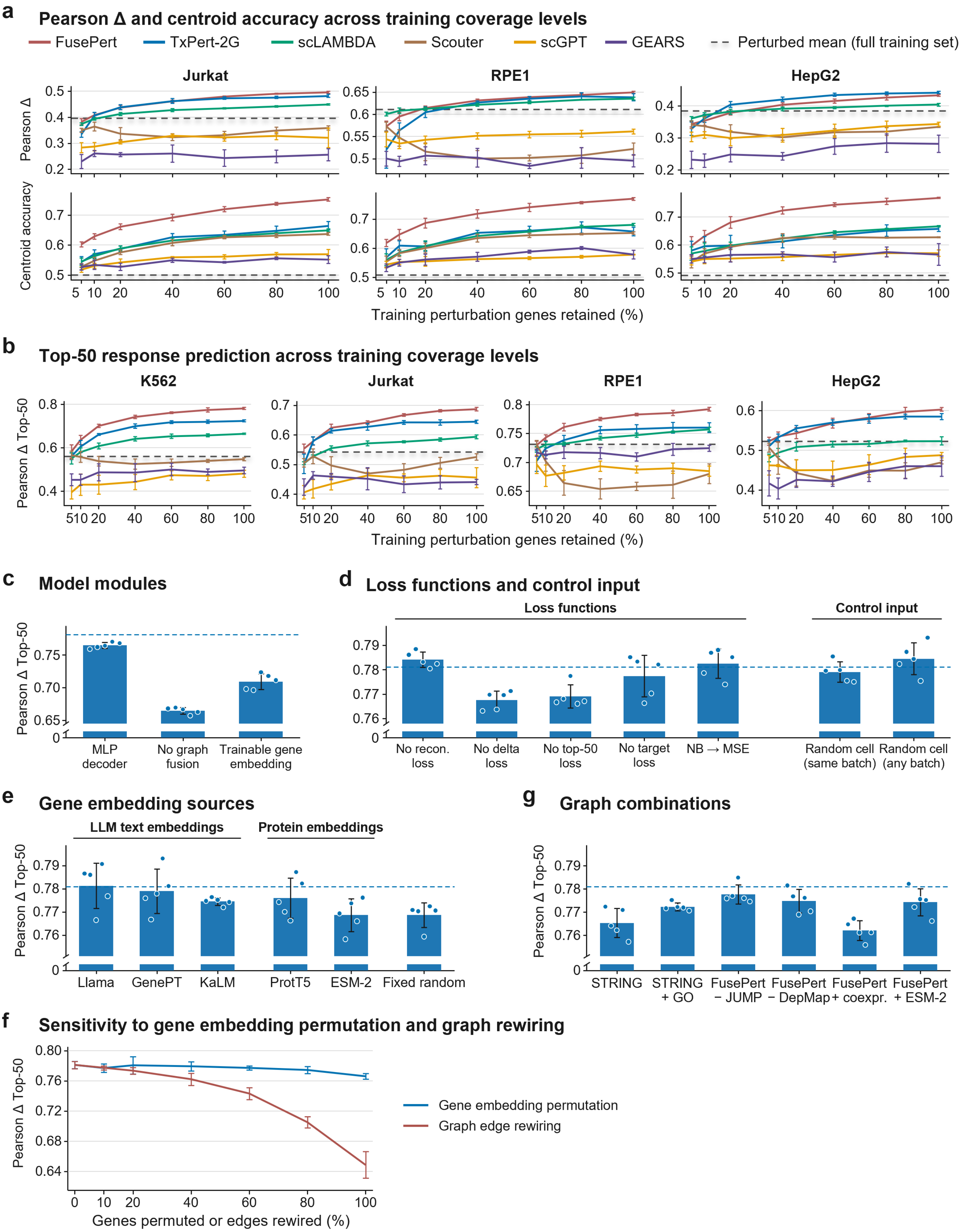

a Pearson Δ and centroid accuracy across training coverage levels
FusePert
TxPert-2G
scLAMBDA
Scouter
scGPT
GEARS
Perturbed mean (full training set)
Jurkat
RPE1
HepG2
Pearson Δ
0.5 0.4 0.3 0.2
0.65 0.6 0.55 0.5
0.4 0.3 0.2
Centroid accuracy
0.7 0.6 0.5
0.7 0.6 0.5
0.7 0.6 0.5
5 10 20 40 60 80 100
5 10 20 40 60 80 100
5 10 20 40 60 80 100
Training perturbation genes retained (%)
b Top-50 response prediction across training coverage levels
K562
Jurkat
RPE1
HepG2
Pearson Δ Top-50
0.8 0.6 0.4
0.7 0.6 0.5 0.4
0.8 0.75 0.7 0.65
0.6 0.5 0.4
5 10 20 40 60 80 100
5 10 20 40 60 80 100
5 10 20 40 60 80 100
5 10 20 40 60 80 100
Training perturbation genes retained (%)
c Model modules
Pearson Δ Top-50
0.75 0.70 0.65 0
MLP decoder
No graph fusion
Trainable gene embedding
d Loss functions and control input
Loss functions
Control input
0.79 0.78 0.77 0.76 0
No recon. loss
No delta loss
No top-50 loss
No target loss
NB → MSE
Random cell (same batch)
Random cell (any batch)
e Gene embedding sources
LLM text embeddings
Protein embeddings
Pearson Δ Top-50
0.79 0.78 0.77 0.76 0
Llama
GenePT
KaLM
ProtT5
ESM-2
Fixed random
g Graph combinations
Pearson Δ Top-50
0.79 0.78 0.77 0.76 0
STRING
STRING + GO
FusePert − JUMP
FusePert − DepMap
FusePert + coexpr.
FusePert + ESM-2
f Sensitivity to gene embedding permutation and graph rewiring
Pearson Δ Top-50
0.80 0.76 0.72 0.68 0.64
0 10 20 40 60 80 100
Genes permuted or edges rewired (%)
Gene embedding permutation
Graph edge rewiring

**Fig. S2. Training perturbation coverage and K562 ablations.** (Related to Fig. 3)

**a,** Pearson Δ and centroid accuracy across training coverage levels in Jurkat, RPE1 and HepG2. The horizontal axis gives the percentage of training targets retained. Vertical scales vary by subplot. At 5–80% coverage, subset seeds 101–105 were paired with training seeds 2026–2030. At 100%, all five fits used every training target.

**b,** Pearson Δ Top-50 across the same coverage levels in K562, Jurkat, RPE1 and HepG2. Dashed lines in a and b show the perturbed-mean score calculated from the full training set for each cell line and metric.

**c,** Comparison of graph fusion, gene initialization and decoder variants on 272 K562 test targets. Panels c–g report Pearson Δ Top-50.

**d,** Comparison of loss functions and control input strategies.

**e,** Comparison of gene features from text embeddings, protein sequence embeddings or fixed random vectors.

**f,** Prediction accuracy as increasing fractions of gene embeddings are permuted or prior edges are rewired.

**g,** Comparison of prior graph combinations. Dashed lines in c–e and g mark the full FusePert model (**Supplementary Table S2**). Model curves and bars in a–g show five-seed means; error bars show sample standard deviations and points over bars show individual fits.

**a** **Prediction in held-out contexts by perturbation exposure in training**

| | Frangieh (cross-condition) | | | | | | Replogle & Nadig (cross-cell type) | | | | | | | |
|---|---|---|---|---|---|---|---|---|---|---|---|---|---|---|
| Held-out context | Control | | IFNg | | Co-culture | | K562 | | Jurkat | | RPE1 | | HepG2 | |
| Method | Seen | Not seen | Seen | Not seen | Seen | Not seen | Seen | Not seen | Seen | Not seen | Seen | Not seen | Seen | Not seen |
| **FusePert** | **0.236** | **0.193** | **0.340** | **0.287** | **0.201** | **0.109** | **0.491** | **0.423** | **0.386** | **0.280** | **0.399** | **0.298** | **0.376** | **0.263** |
| TxPert-2G | 0.039 | 0.039 | 0.107 | 0.121 | 0.074 | 0.103 | 0.394 | 0.369 | 0.297 | 0.219 | 0.250 | 0.177 | 0.319 | 0.219 |
| scLAMBDA | 0.034 | 0.040 | 0.032 | 0.033 | −0.004 | 0.007 | 0.281 | 0.243 | 0.211 | 0.155 | 0.134 | 0.104 | 0.231 | 0.161 |
| GEARS | 0.096 | 0.116 | 0.106 | 0.120 | 0.065 | 0.066 | 0.267 | 0.261 | 0.199 | 0.158 | 0.227 | 0.211 | 0.185 | 0.140 |
| Scouter | 0.011 | −0.004 | 0.030 | 0.015 | 0.009 | 0.006 | 0.240 | 0.193 | 0.161 | 0.109 | 0.132 | 0.099 | 0.084 | 0.038 |
| scGPT | 0.000 | −0.008 | 0.041 | 0.032 | −0.008 | −0.010 | 0.232 | 0.145 | 0.151 | 0.083 | 0.179 | 0.142 | 0.142 | 0.079 |

**b** **Precision@50 for response genes**

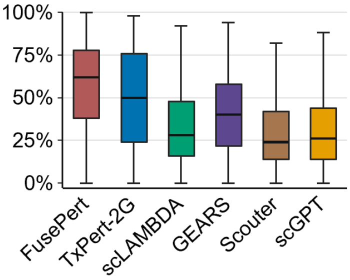


**c** **Precision of response-gene recovery in K562**

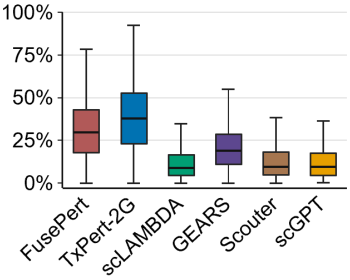


**d** **Recall of response-gene recovery in K562**

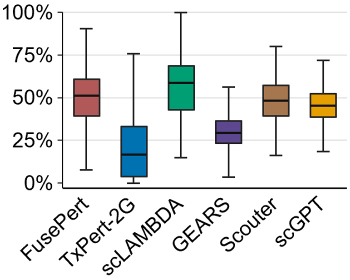


**e** **AUROC for response-gene detection**

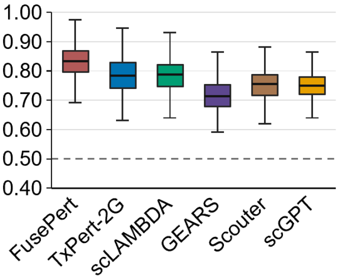


**f** **Response-gene counts per K562 perturbation**

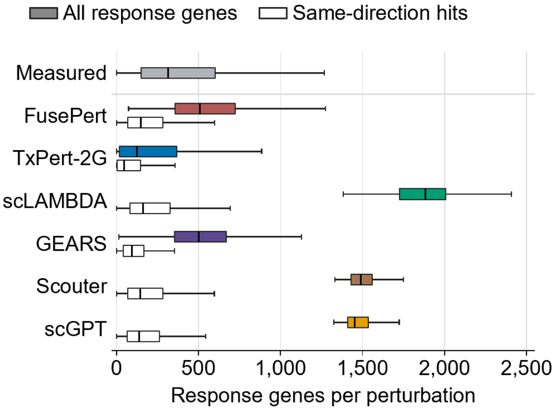


| | **Median** | |
|---|---|---|
| | All | Hits |
| Measured | 316 | — |
| FusePert | 508 | 149 |
| TxPert-2G | 125 | 47 |
| scLAMBDA | 1,882 | 161 |
| GEARS | 503 | 93 |
| Scouter | 1,488 | 145 |
| scGPT | 1,453 | 140 |

**g** **Predicting the K562 response versus direct source-cell transfer**

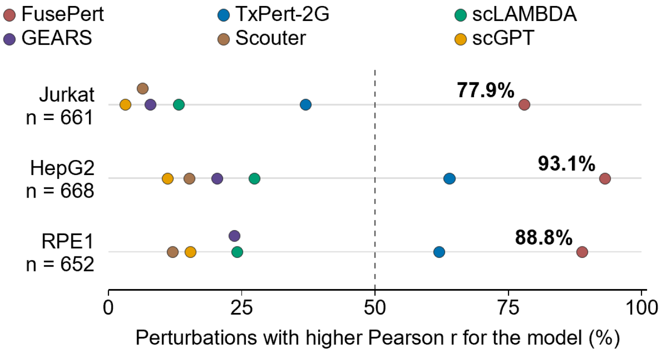


**h** **Hallmark pathway response correlation in held-out K562**

| | FusePert | TxPert-2G | scLAMBDA | GEARS | Scouter | scGPT |
|---|---|---|---|---|---|---|
| Adipogenesis | 0.74 | 0.70 | 0.48 | 0.04 | 0.59 | 0.43 |
| Androgen response | 0.60 | 0.45 | 0.40 | 0.01 | 0.42 | 0.55 |
| Apical junction | 0.28 | 0.18 | 0.11 | −0.02 | 0.20 | 0.28 |
| Apoptosis | 0.51 | 0.40 | 0.44 | 0.25 | 0.39 | 0.35 |
| Bile acid metabolism | 0.57 | 0.36 | 0.26 | −0.02 | 0.44 | 0.46 |
| Cholesterol homeostasis | 0.62 | 0.51 | 0.14 | 0.26 | 0.54 | 0.58 |
| Complement | 0.47 | 0.32 | 0.14 | 0.18 | 0.30 | 0.39 |
| DNA repair | 0.64 | 0.52 | 0.52 | 0.00 | 0.44 | 0.55 |
| E2F targets | 0.45 | 0.24 | 0.45 | 0.24 | 0.31 | 0.38 |
| Estrogen response early | 0.56 | 0.54 | 0.33 | −0.03 | 0.48 | 0.45 |
| Estrogen response late | 0.59 | 0.47 | 0.33 | 0.16 | 0.43 | 0.43 |
| Fatty acid metabolism | 0.64 | 0.40 | 0.51 | 0.10 | 0.39 | 0.37 |
| G2M checkpoint | 0.38 | 0.18 | 0.38 | 0.21 | 0.28 | 0.34 |
| Glycolysis | 0.62 | 0.36 | 0.34 | 0.15 | 0.38 | 0.30 |
| Heme metabolism | 0.63 | 0.53 | 0.55 | 0.15 | 0.52 | 0.56 |
| Hypoxia | 0.68 | 0.52 | 0.14 | 0.05 | 0.43 | 0.06 |
| IL-2–STAT5 signaling | 0.58 | 0.55 | 0.24 | −0.05 | 0.45 | 0.24 |
| IL-6–JAK–STAT3 signaling | 0.53 | 0.38 | 0.45 | 0.25 | 0.43 | 0.42 |
| Interferon alpha response | 0.53 | 0.34 | 0.28 | 0.16 | 0.42 | 0.32 |

| | FusePert | TxPert-2G | scLAMBDA | GEARS | Scouter | scGPT |
|---|---|---|---|---|---|---|
| Interferon gamma response | 0.45 | 0.34 | 0.32 | 0.18 | 0.33 | 0.31 |
| Mitotic spindle | 0.33 | 0.07 | 0.21 | −0.08 | 0.21 | 0.27 |
| mTORC1 signaling | 0.60 | 0.41 | 0.40 | 0.28 | 0.42 | 0.35 |
| MYC targets V1 | 0.56 | 0.24 | 0.51 | 0.18 | 0.34 | 0.52 |
| MYC targets V2 | 0.65 | 0.39 | 0.50 | 0.12 | 0.45 | 0.62 |
| Oxidative phosphorylation | 0.70 | 0.73 | 0.56 | 0.02 | 0.60 | 0.57 |
| p53 pathway | 0.56 | 0.52 | 0.46 | 0.28 | 0.45 | 0.30 |
| Peroxisome | 0.62 | 0.56 | 0.35 | 0.05 | 0.45 | 0.47 |
| PI3K–AKT–mTOR signaling | 0.56 | 0.37 | 0.36 | −0.03 | 0.35 | 0.38 |
| Protein secretion | 0.65 | 0.52 | 0.15 | 0.20 | 0.45 | 0.27 |
| Reactive oxygen species pathway | 0.47 | 0.33 | 0.14 | 0.00 | 0.36 | 0.13 |
| Spermatogenesis | 0.42 | 0.10 | 0.37 | 0.02 | 0.19 | 0.33 |
| TGF-β signaling | 0.56 | 0.40 | 0.23 | 0.23 | 0.31 | 0.34 |
| TNF-α signaling via NF-κB | 0.62 | 0.53 | 0.48 | 0.40 | 0.47 | 0.38 |
| Unfolded protein response | 0.53 | 0.27 | 0.31 | 0.16 | 0.32 | 0.34 |
| UV response down | 0.47 | 0.36 | 0.15 | 0.18 | 0.29 | 0.30 |
| UV response up | 0.54 | 0.57 | 0.41 | 0.09 | 0.44 | 0.50 |
| Wnt/β-catenin signaling | 0.44 | 0.49 | 0.41 | 0.02 | 0.47 | 0.43 |
| Xenobiotic metabolism | 0.67 | 0.52 | 0.19 | 0.03 | 0.39 | 0.18 |
| **Mean (38 pathways)** | **0.55** | **0.41** | **0.34** | **0.12** | **0.40** | **0.38** |

Spearman ρ: −0.1 0 0.2 0.4 0.6 0.8

**Fig. S3. Cross-context prediction of perturbation responses.** (Related to Fig. 4)

**a,** Mean Pearson $\Delta$ for targets seen or unseen during training in each of seven held-out contexts (seed 2026). The unseen category includes targets perturbed only in validation. Readout selection used cells from all contexts, as in Fig. 4a.

**b,** Precision among the 50 genes with the largest absolute predicted expression changes for each of 1,057 K562 perturbations. A hit requires a measured absolute change of at least 0.10 log-normalized units in the predicted direction.

**c,** Precision for response-gene detection across the same perturbations. A hit requires matching signs and $|\Delta| \geq 0.10$ in both profiles. The denominator is the number of predicted responders.

**d,** Recall for response-gene detection, using the same hits as in c and the number of measured responders as the denominator.

**e,** Area under the receiver operating characteristic curve for ranking 5,000 readouts by predicted $|\Delta|$. Measured increases and decreases both count as positives.

**f,** Measured and predicted numbers of responding genes per perturbation and the number of same-direction hits. In b–f, boxes span the interquartile range (IQR), center lines mark medians and whiskers extend to the most extreme values within 1.5 × IQR.

**g,** Comparison of model prediction with direct transfer from each source cell line. Bars give the percentage of shared targets for which the prediction has a higher Pearson correlation with the measured K562 response than the corresponding source measurement.

**h,** Spearman correlations between predicted and measured Hallmark pathway responses in held-out K562 cells. Of the 50 Hallmark gene sets, 38 had at least 10 members and at least 20% of their members among the 5,000 readout genes (**Supplementary Table S3**). For each perturbation, the pathway response was the mean signed expression change across its measured member genes. Each pathway row gives the correlation across the 1,057 perturbations shared by all six methods. The final row gives the unweighted mean across pathways.

#### a Strongest 25% of pairs within each stratum

Residual Pearson r (color scale: −1, 0, 1)

| | | FusePert | TxPert-2G | scLAMBDA | GEARS | Scouter | scGPT |
|---|---|---|---|---|---|---|---|
| **Seen-0** | *CNN1 + UBASH3A* | **−0.02** | −0.57 | −0.54 | −0.64 | −0.53 | −0.52 |
| | *KIF18B + KIF2C* | 0.58 | 0.79 | 0.77 | **0.81** | 0.75 | 0.78 |
| | *FEV + MAP7D1* | **0.10** | −0.36 | −0.36 | −0.50 | −0.08 | −0.35 |
| **Seen-1** | *CEBPA + CEBPE* | 0.98 | 0.99 | **0.99** | 0.97 | 0.98 | 0.98 |
| | *CEBPA + CEBPB* | 0.93 | 0.95 | 0.94 | 0.94 | 0.92 | **0.96** |
| | *CEBPA + JUN* | 0.51 | 0.50 | 0.58 | **0.59** | 0.41 | 0.53 |
| | *DUSP9 + MAPK1* | 0.92 | 0.89 | 0.61 | **0.96** | 0.68 | 0.68 |
| | *CEBPE + CNN1* | **0.95** | 0.87 | 0.70 | 0.86 | 0.84 | 0.80 |
| | *MAP2K6 + SPI1* | **0.90** | 0.76 | 0.84 | 0.61 | −0.47 | 0.61 |

| | | FusePert | TxPert-2G | scLAMBDA | GEARS | Scouter | scGPT |
|---|---|---|---|---|---|---|---|
| **Seen-1** | *IGDCC3 + PRTG* | 0.97 | **0.98** | 0.96 | 0.98 | 0.85 | 0.98 |
| | *CEBPA + KLF1* | 0.57 | 0.54 | 0.57 | **0.74** | 0.45 | 0.50 |
| | *PLK4 + STIL* | 0.71 | **0.72** | 0.63 | 0.55 | 0.55 | 0.52 |
| | *CBL + UBASH3A* | **0.82** | 0.72 | 0.42 | 0.39 | 0.68 | 0.15 |
| | *MAPK1 + PRTG* | **0.90** | 0.82 | 0.83 | 0.85 | 0.80 | 0.79 |
| **Seen-2** | *CEBPE + SET* | 0.96 | 0.95 | 0.92 | 0.78 | 0.97 | **0.98** |
| | *CEBPB + JUN* | 0.44 | 0.51 | 0.44 | **0.59** | 0.51 | 0.40 |
| | *IKZF3 + MAPK1* | 0.93 | 0.93 | **0.95** | 0.87 | 0.93 | 0.76 |
| | *RHOXF2 + SET* | 0.75 | 0.77 | **0.81** | 0.75 | 0.51 | 0.79 |

#### b All test pairs

#### c Top 50% by non-additive strength

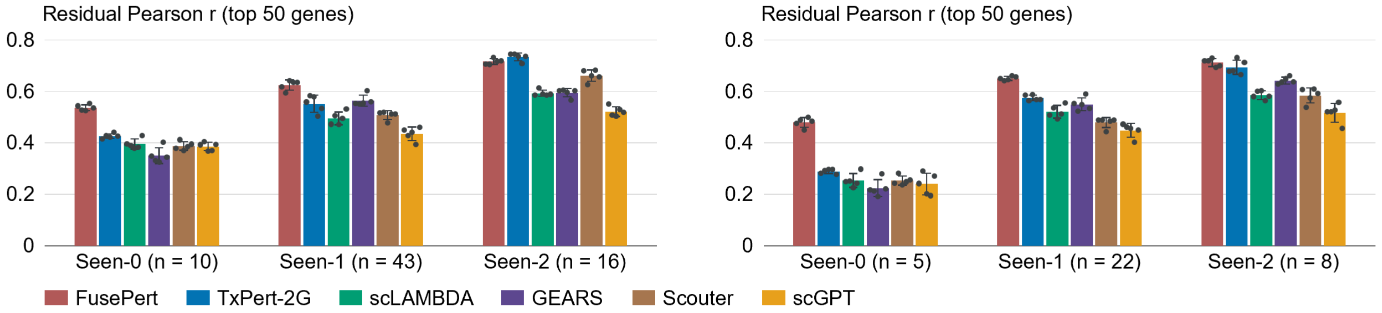



#### d Pathway enrichment in candidate erythroid clusters

| | Pathway | C7 | C12 | C14 | C16 | **C17** | C24 | C25 | C29 | C30 |
|---|---|---|---|---|---|---|---|---|---|---|
| **Up** | Heme metabolism | 4.3e−12 | 3.7e−8 | 3.7e−8 | 2.6e−10 | **1.9e−11** | 3.2e−6 | 1.6e−4 | 3.7e−7 | 1.9e−11 |
| | Hydrogen peroxide catabolic process | 5.8e−6 | 2.7e−4 | 9.1e−6 | 9.1e−6 | **9.1e−6** | 9.1e−6 | 2.7e−4 | 9.1e−6 | 2.7e−4 |
| | Hydrogen peroxide metabolic process | 2.9e−5 | 8.9e−4 | 4.4e−5 | 4.4e−5 | **1.5e−6** | 4.4e−5 | 4.4e−5 | 4.4e−5 | 4.4e−5 |
| **Down** | MYC targets V1 | 7.9e−24 | 1.0e−27 | 1.0e−27 | 1.5e−22 | **1.5e−22** | 1.0e−27 | 1.5e−22 | 1.5e−22 | 3.9e−25 |
| | Eukaryotic translation elongation | — | — | 4.2e−8 | 5.6e−34 | **1.5e−5** | 1.5e−5 | 0.002 | 0.018 | 1.6e−9 |
| | E2F targets | — | 3.3e−6 | 0.002 | 0.021 | **9.2e−5** | 0.002 | 9.2e−5 | 7.8e−8 | 4.1e−4 |
| | RNA metabolism | 0.015 | 6.5e−5 | 1.1e−6 | 3.0e−15 | **1.1e−6** | 2.5e−7 | 1.1e−6 | 6.5e−5 | 4.6e−6 |
| | Peptide chain elongation | — | — | 6.6e−7 | 2.1e−32 | **1.6e−4** | 1.6e−4 | 0.015 | — | 2.9e−8 |
| | Formation of a pool of free 40S subunits | — | — | 2.4e−7 | 4.3e−29 | **5.3e−5** | 3.9e−6 | 0.005 | 0.033 | 4.8e−10 |
| | Translation | 7.2e−4 | — | 3.2e−5 | 1.5e−21 | **5.5e−6** | 1.3e−7 | 7.2e−4 | 0.003 | 2.0e−9 |
| | mTORC1 signaling | 3.0e−4 | 0.001 | 0.006 | — | **0.020** | 0.001 | 0.020 | 0.020 | 0.020 |

Top 2 pathways per cluster and direction · up to 100 genes versus control

— q ≥ 0.05 or <3 hits

#### e C17 top-response genes

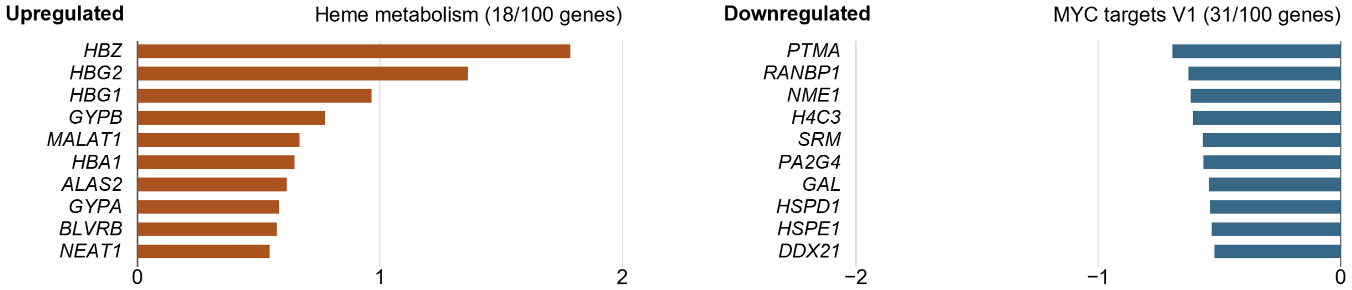



#### f Erythroid marker expression

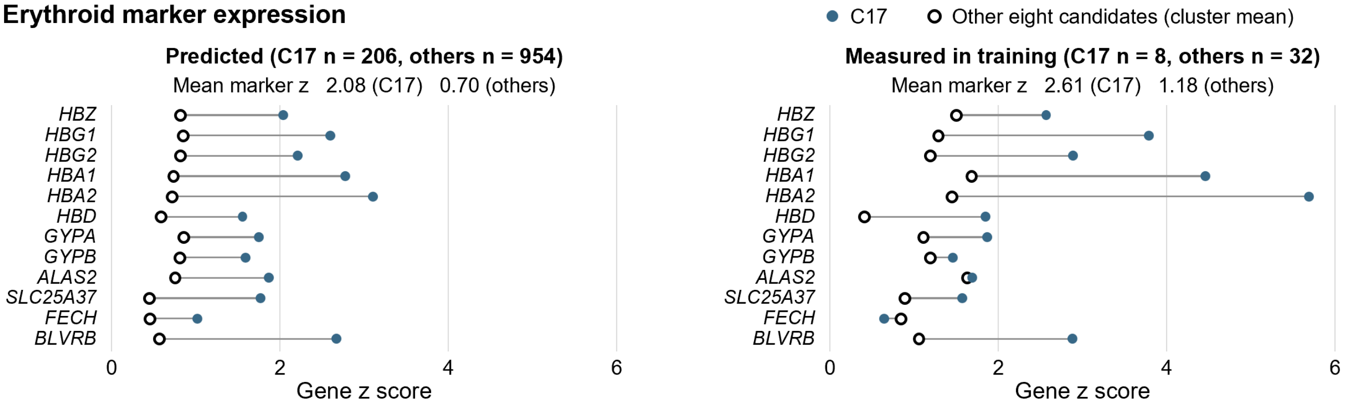

**Fig. S4. Non-additive perturbation responses and candidate erythroid clusters.**
(Related to Fig. 5)

**a,** Residual correlations for the quarter of gene pairs with the strongest measured non-additivity within each Seen stratum. Pairs are ranked by mean squared residual ($\Delta_{AB} - \Delta_A - \Delta_B$) across 5,000 genes. Correlations use the 50 largest absolute measured residuals per pair. Bold marks the highest five-fit mean for each pair.

**b,** Residual correlations for all pairs, grouped by the number of constituents perturbed individually in training (Seen-0, Seen-1 or Seen-2).

**c,** Residual correlations for the strongest half of each stratum. Bars in b and c give means and sample standard deviations across five fits.

**d,** Pathway enrichment for predicted increases and decreases in nine candidate erythroid clusters. Up to 100 genes with $|\Delta| \geq 0.05$ per direction were tested against 5,000 readouts. Rows pool the top two qualifying terms per cluster and direction. Cells give Benjamini–Hochberg q values across 565,760 one-sided hypergeometric tests. Dashes indicate $q \geq 0.05$ or fewer than three overlapping genes. Each cell reports the adjusted value for its own cluster and direction.

**e,** Ten largest predicted increases and decreases in cluster C17 relative to control. The horizontal axis gives mean change in log-normalized expression.

**f,** Standardized expression of 12 erythroid markers in C17 and the equally weighted mean of the other eight clusters. Predicted profiles cover 206 C17 and 954 other conditions. Measured profiles cover the 8 and 32 conditions used for training, respectively. Values are standardized across the 5,565 predicted conditions.

**a** **Source contributions across transformer layers**

| | Seed 2026 | | | | Seed 2027 | | | | Seed 2028 | | | | Seed 2029 | | | | Seed 2030 | | | |
|---|---|---|---|---|---|---|---|---|---|---|---|---|---|---|---|---|---|---|---|---|
| | L1 | L2 | L3 | L4 | L1 | L2 | L3 | L4 | L1 | L2 | L3 | L4 | L1 | L2 | L3 | L4 | L1 | L2 | L3 | L4 |
| STRING | 0.294 | 0.949 | 0.230 | 0.218 | 0.285 | 1.062 | 1.363 | 0.606 | 0.226 | 0.711 | 0.353 | 2.177 | 0.213 | 0.199 | 1.388 | 0.739 | 0.190 | 1.058 | 0.584 | 0.337 |
| GO | 0.099 | 0.614 | 0.675 | 0.856 | 0.126 | 0.912 | 1.039 | 0.884 | 0.118 | 0.231 | 0.208 | 0.168 | 0.110 | 0.448 | 0.166 | 0.338 | 0.102 | 0.451 | 0.188 | 0.311 |
| DepMap | 0.216 | 0.478 | 0.203 | 0.927 | 0.205 | 0.536 | 0.611 | 0.868 | 0.153 | 0.132 | 1.022 | 0.662 | 0.150 | 0.529 | 0.801 | 0.650 | 0.140 | 0.366 | 0.977 | 0.482 |
| JUMP | 0.087 | 0.238 | 0.138 | 0.254 | 0.154 | 0.096 | 0.144 | 0.273 | 0.098 | 0.119 | 0.188 | 0.608 | 0.107 | 0.078 | 0.205 | 0.195 | 0.084 | 0.116 | 0.220 | 0.429 |
| Bias | 0.279 | 0.414 | 0.372 | 0.606 | 0.247 | 0.378 | 0.354 | 0.447 | 0.278 | 0.331 | 0.397 | 0.498 | 0.230 | 0.300 | 0.401 | 0.274 | 0.222 | 0.407 | 0.515 | 0.393 |

Mean |NRAM| 0 1.1 2.2 Shared scale across seeds

**b** **Heme, iron and globin-associated genes**

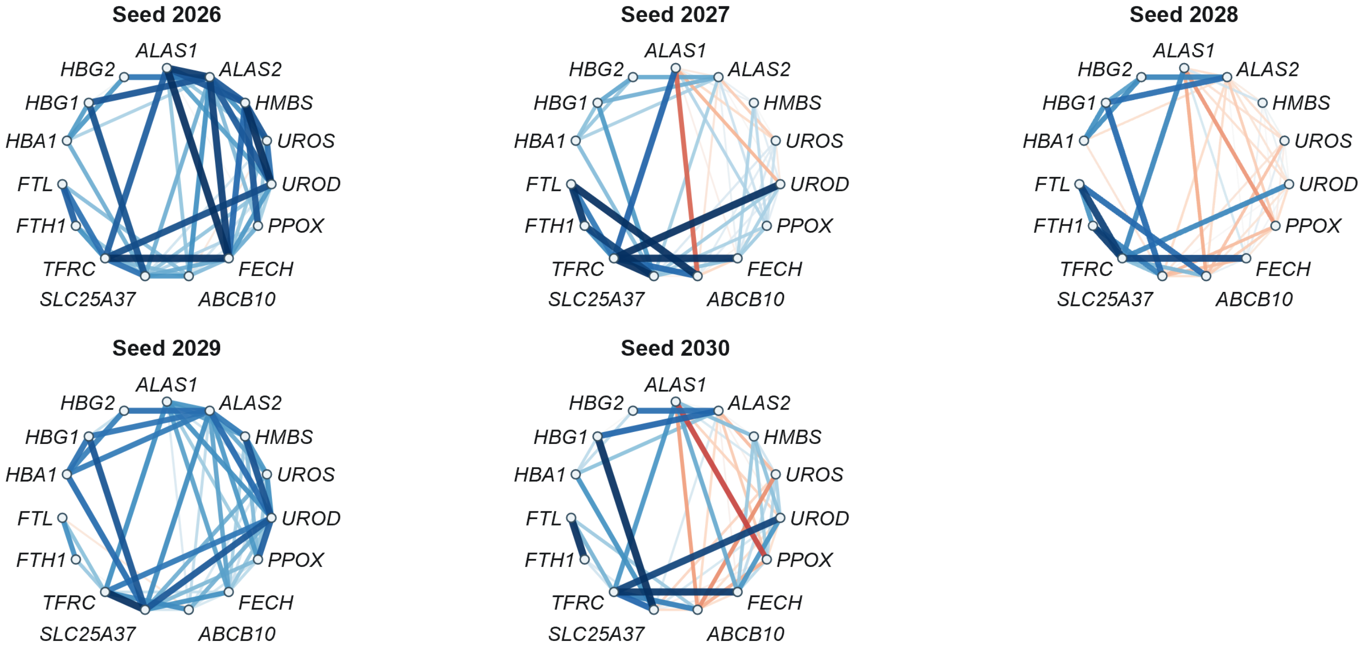



**c** **Erythroid transcriptional regulators**

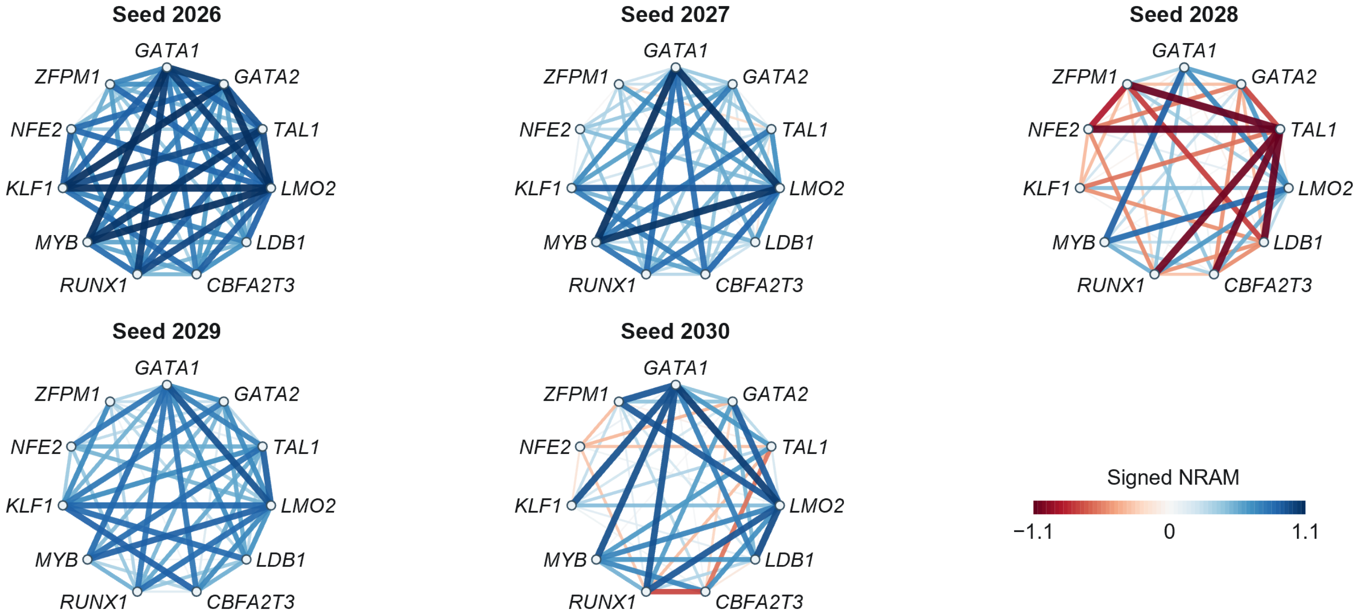

**Fig. S5. Source contributions and subnetwork reweighting across training seeds.**
(Related to Fig. 6)

**a,** Mean absolute neighborhood relative attention margins (NRAM) by prior source and transformer layer in five K562 fits. The heatmaps include the bias term and share a color scale. Values summarize non-self edges after averaging attention heads and edge directions.

**b,** Learned margins for 51 edges among heme, iron and globin genes across the five fits.

**c,** Learned margins for 49 edges among erythroid regulators in the same fits. Blue and red denote positive and negative four-layer means. Width shows absolute magnitude. Both scales saturate at $|\mathrm{NRAM}| = 1.1$. Node positions are fixed within each network.

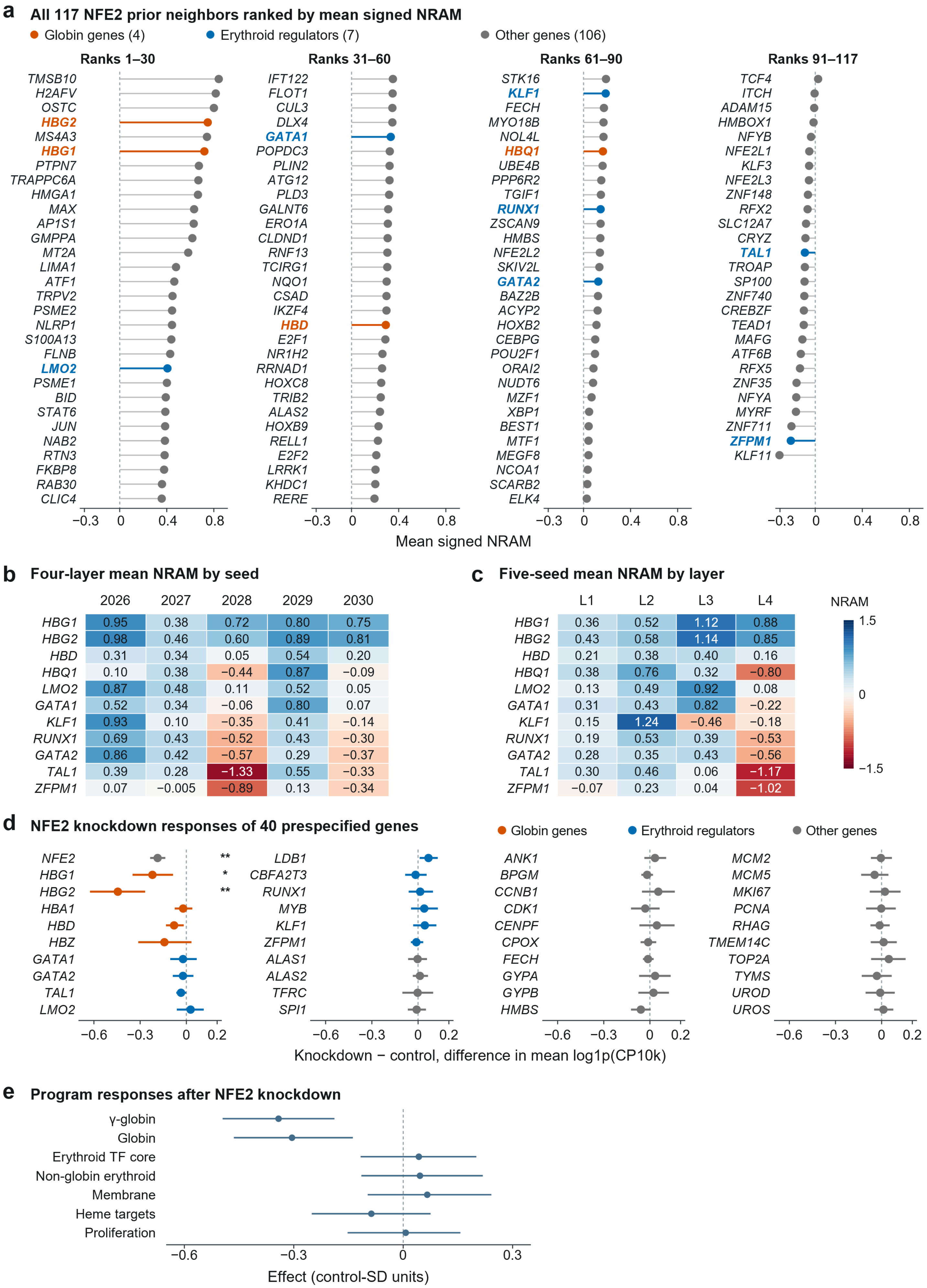

a All 117 NFE2 prior neighbors ranked by mean signed NRAM
Globin genes (4)
Erythroid regulators (7)
Other genes (106)
Ranks 1–30
TMSB10
H2AFV
OSTC
HBG2
MS4A3
HBG1
PTPN7
TRAPPC6A
HMGA1
MAX
AP1S1
GMPPA
MT2A
LIMA1
ATF1
TRPV2
PSME2
NLRP1
S100A13
FLNB
LMO2
PSME1
BID
STAT6
JUN
NAB2
RTN3
FKBP8
RAB30
CLIC4
−0.3 0 0.4 0.8
Ranks 31–60
IFT122
FLOT1
CUL3
DLX4
GATA1
POPDC3
PLIN2
ATG12
PLD3
GALNT6
ERO1A
CLDND1
RNF13
TCIRG1
NQO1
CSAD
IKZF4
HBD
E2F1
NR1H2
RRNAD1
HOXC8
TRIB2
ALAS2
HOXB9
RELL1
E2F2
LRRK1
KHDC1
RERE
−0.3 0 0.4 0.8
Ranks 61–90
STK16
KLF1
FECH
MYO18B
NOL4L
HBQ1
UBE4B
PPP6R2
TGIF1
RUNX1
ZSCAN9
HMBS
NFE2L2
SKIV2L
GATA2
BAZ2B
ACYP2
HOXB2
CEBPG
POU2F1
ORAI2
NUDT6
MZF1
XBP1
BEST1
MTF1
MEGF8
NCOA1
SCARB2
ELK4
−0.3 0 0.4 0.8
Ranks 91–117
TCF4
ITCH
ADAM15
HMBOX1
NFYB
NFE2L1
KLF3
NFE2L3
ZNF148
RFX2
SLC12A7
CRYZ
TAL1
TROAP
SP100
ZNF740
CREBZF
TEAD1
MAFG
ATF6B
RFX5
ZNF35
NFYA
MYRF
ZNF711
ZFPM1
KLF11
−0.3 0 0.4 0.8
Mean signed NRAM
b Four-layer mean NRAM by seed
2026 2027 2028 2029 2030
HBG1 0.95 0.38 0.72 0.80 0.75
HBG2 0.98 0.46 0.60 0.89 0.81
HBD 0.31 0.34 0.05 0.54 0.20
HBQ1 0.10 0.38 −0.44 0.87 −0.09
LMO2 0.87 0.48 0.11 0.52 0.05
GATA1 0.52 0.34 −0.06 0.80 0.07
KLF1 0.93 0.10 −0.35 0.41 −0.14
RUNX1 0.69 0.43 −0.52 0.43 −0.30
GATA2 0.86 0.42 −0.57 0.29 −0.37
TAL1 0.39 0.28 −1.33 0.55 −0.33
ZFPM1 0.07 −0.005 −0.89 0.13 −0.34
c Five-seed mean NRAM by layer
L1 L2 L3 L4
HBG1 0.36 0.52 1.12 0.88
HBG2 0.43 0.58 1.14 0.85
HBD 0.21 0.38 0.40 0.16
HBQ1 0.38 0.76 0.32 −0.80
LMO2 0.13 0.49 0.92 0.08
GATA1 0.31 0.43 0.82 −0.22
KLF1 0.15 1.24 −0.46 −0.18
RUNX1 0.19 0.53 0.39 −0.53
GATA2 0.28 0.35 0.43 −0.56
TAL1 0.30 0.46 0.06 −1.17
ZFPM1 −0.07 0.23 0.04 −1.02
NRAM
1.5
0
−1.5
d NFE2 knockdown responses of 40 prespecified genes
Globin genes
Erythroid regulators
Other genes
NFE2 **
HBG1 *
HBG2 **
HBA1
HBD
HBZ
GATA1
GATA2
TAL1
LMO2
−0.6 −0.3 0 0.2
LDB1
CBFA2T3
RUNX1
MYB
KLF1
ZFPM1
ALAS1
ALAS2
TFRC
SPI1
−0.6 −0.3 0 0.2
ANK1
BPGM
CCNB1
CDK1
CENPF
CPOX
FECH
GYPA
GYPB
HMBS
−0.6 −0.3 0 0.2
MCM2
MCM5
MKI67
PCNA
RHAG
TMEM14C
TOP2A
TYMS
UROD
UROS
−0.6 −0.3 0 0.2
Knockdown − control, difference in mean log1p(CP10k)
e Program responses after NFE2 knockdown
γ-globin
Globin
Erythroid TF core
Non-globin erythroid
Membrane
Heme targets
Proliferation
−0.6 −0.3 0 0.3
Effect (control-SD units)

**Fig. S6. NFE2 prior neighborhood and knockdown responses.** (Related to Fig. 6)

**a,** Ranked margins for all 117 prior neighbors of *NFE2*. Points show signed neighborhood relative attention margins (NRAM) averaged across four layers and five fits. Vermilion identifies globin genes, blue erythroid regulators and gray other genes.

**b,** Margins by training seed for the 11 neighbors in Fig. 6f, averaged across four layers.

**c,** Margins by transformer layer for the same neighbors, averaged across five seeds.

**d,** Expression changes for 40 prespecified genes in 145 *NFE2*-knockdown cells relative to 31,163 matched K562 controls. Changes in mean log(1 + counts per 10,000) are weighted by the number of knockdown cells in each of 108 GEM groups. Colors follow a.

**e,** Changes in seven expression programs after *NFE2* knockdown, in control standard deviation units. Intervals in d and e are 95% paired bootstrap intervals (4,000 GEM-group resamples). In d, one and two asterisks mark Benjamini–Hochberg $q < 0.05$ and $q < 0.01$, respectively (4,999 within-group permutations, 40 genes, seven programs and two program contrasts).

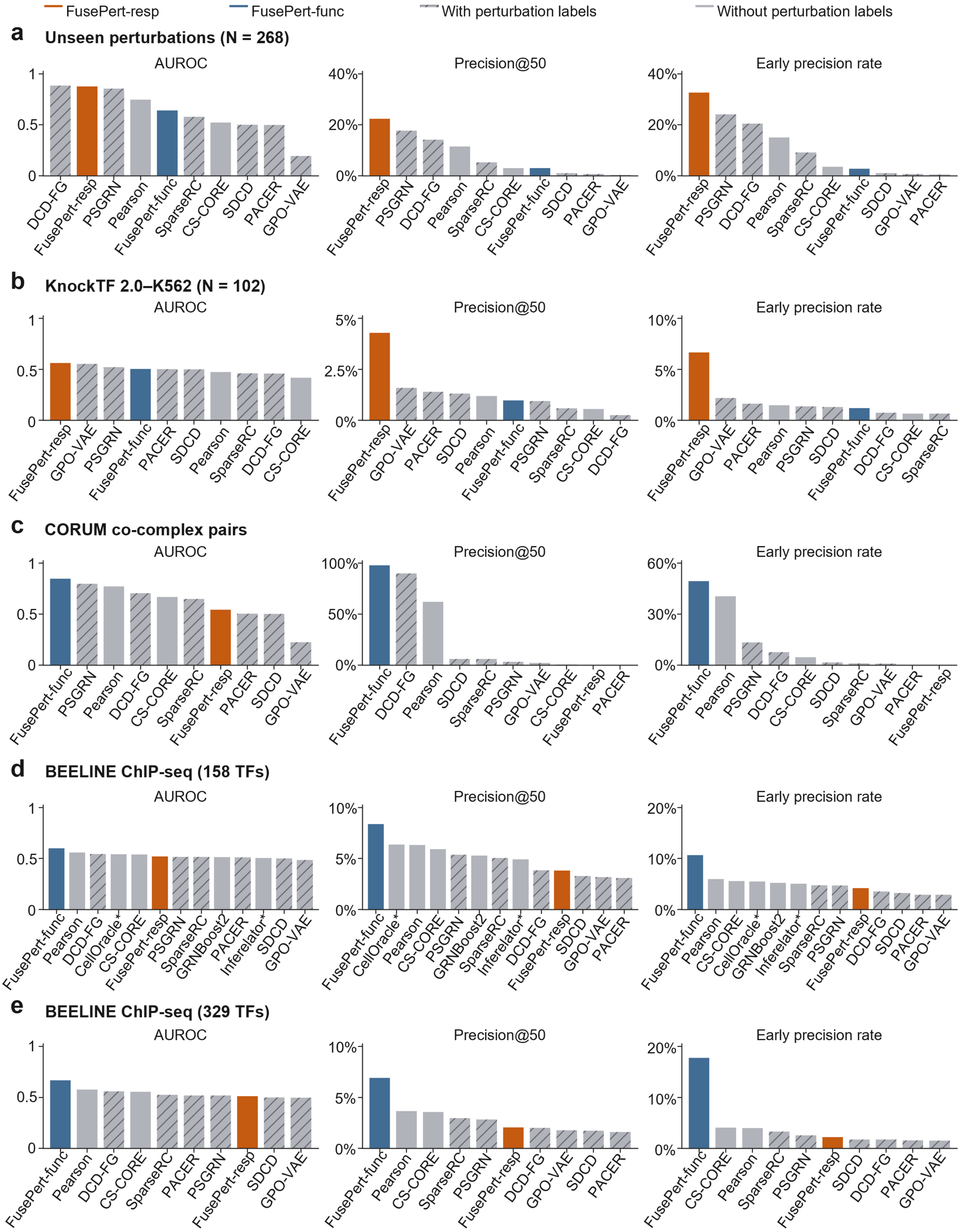


* CellOracle uses no motif prior. Inferelator uses no regulatory prior.

**Fig. S7. Network reconstruction benchmarks.** (Related to Fig. 7)

**a,** Recovery of measured response genes for 268 held-out K562 perturbations. Scores are averaged across targets.

**b,** Recovery of response genes for 102 transcription factors in KnockTF. Scores are averaged over experiments within each factor and then across factors.

**c,** Recovery of protein pairs belonging to the same CORUM complex among 14,674,653 eligible unordered pairs.

**d,** Recovery of BEELINE ChIP-seq targets across 158 transcription factors.

**e,** The same comparison for the 329-factor reference. Both panels give equal weight to each factor.

Within each row, methods are ranked by AUROC, precision at 50 and early precision. Early precision uses the top quarter of the number of reference positives as its cutoff, rounded down with a minimum of one. Orange and blue identify FusePert-resp and FusePert-func, respectively. Hatching and solid gray distinguish baselines evaluated with and without perturbation labels, respectively.

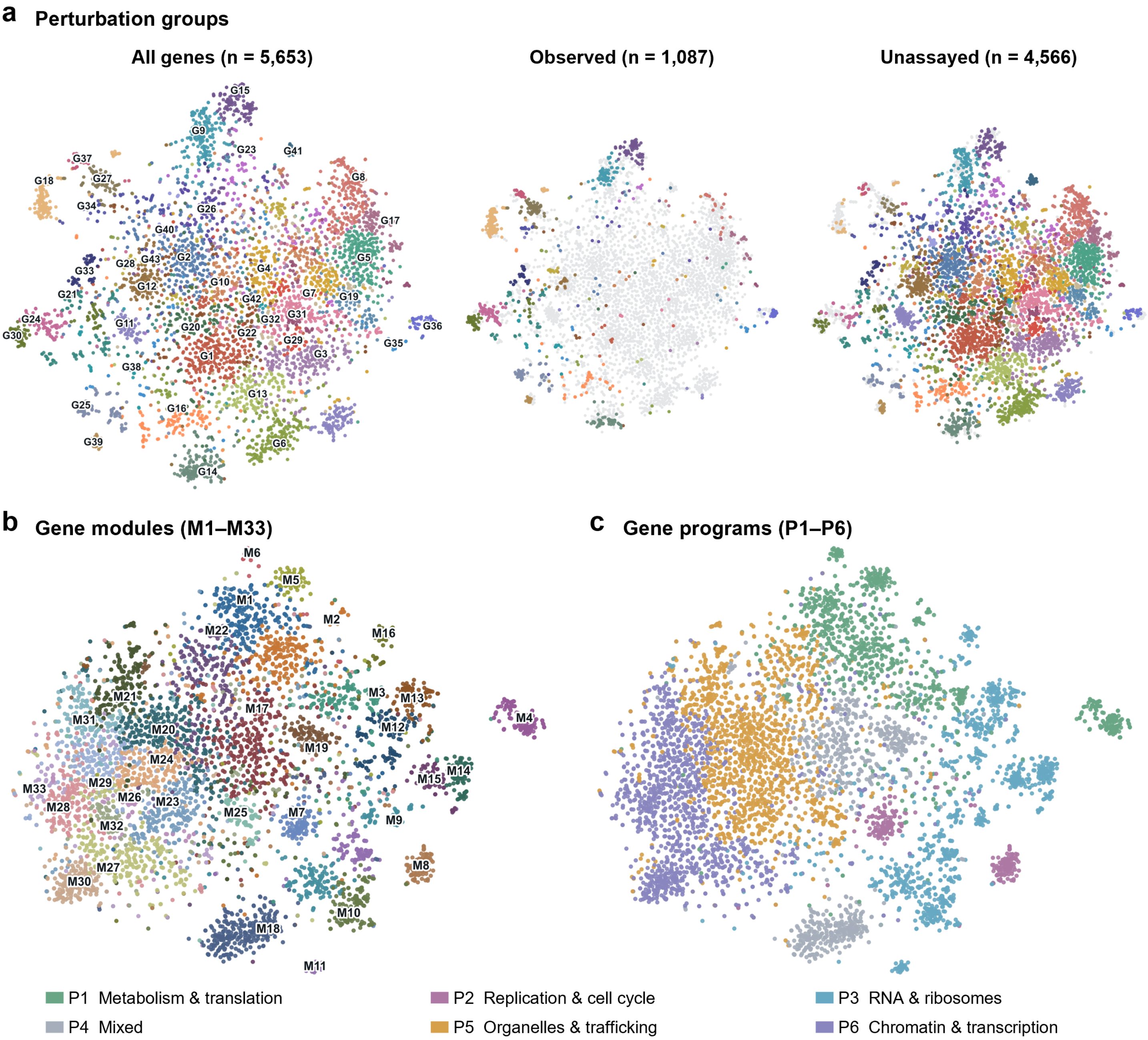


**Fig. S8. Perturbation groups and gene programs in K562.** (Related to Fig. 7)

**a,** t-SNE projection of 5,653 genes colored by perturbation group (left). The middle and right panels highlight 1,087 assayed and 4,566 unassayed genes, respectively, at the same coordinates. Gray marks the remaining genes.

**b,** t-SNE projection of 5,632 genes colored by functional module.

**c,** The same projection colored by biological program. The 43 perturbation groups and 33 functional modules were assigned before projection. The 21 genes outside the functional network appear only in (**a**) (**Supplementary Tables S7–S9**).

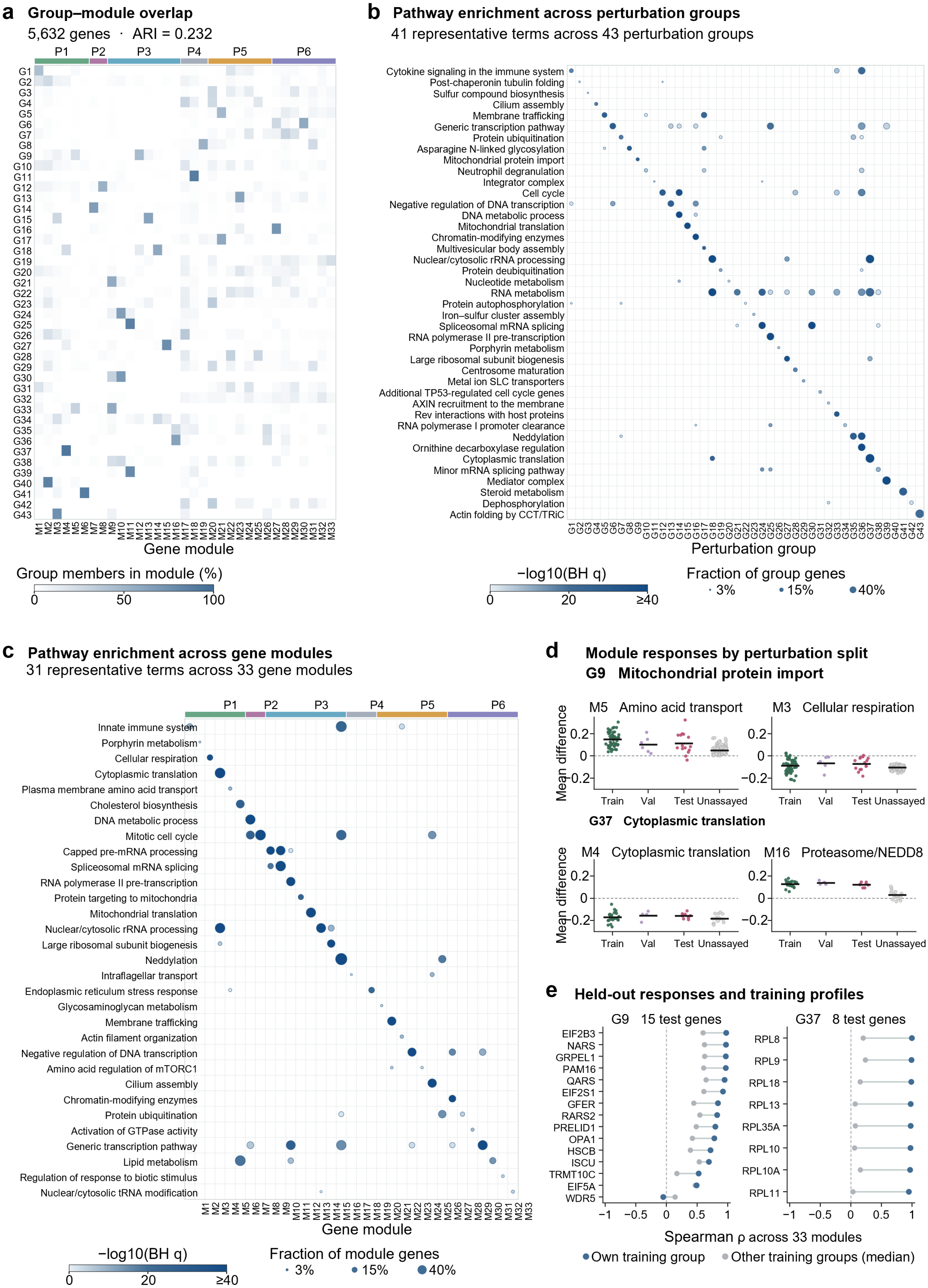

a Group–module overlap
5,632 genes · ARI = 0.232
P1 P2 P3 P4 P5 P6
G1
G2
G3
G4
G5
G6
G7
G8
G9
G10
G11
G12
G13
G14
G15
G16
G17
G18
G19
G20
G21
G22
G23
G24
G25
G26
G27
G28
G29
G30
G31
G32
G33
G34
G35
G36
G37
G38
G39
G40
G41
G42
G43
M1 M2 M3 M4 M5 M6 M7 M8 M9 M10 M11 M12 M13 M14 M15 M16 M17 M18 M19 M20 M21 M22 M23 M24 M25 M26 M27 M28 M29 M30 M31 M32 M33
Gene module
Group members in module (%)
0 50 100
b Pathway enrichment across perturbation groups
41 representative terms across 43 perturbation groups
Cytokine signaling in the immune system
Post-chaperonin tubulin folding
Sulfur compound biosynthesis
Cilium assembly
Membrane trafficking
Generic transcription pathway
Protein ubiquitination
Asparagine N-linked glycosylation
Mitochondrial protein import
Neutrophil degranulation
Integrator complex
Cell cycle
Negative regulation of DNA transcription
DNA metabolic process
Mitochondrial translation
Chromatin-modifying enzymes
Multivesicular body assembly
Nuclear/cytosolic rRNA processing
Protein deubiquitination
Nucleotide metabolism
RNA metabolism
Protein autophosphorylation
Iron–sulfur cluster assembly
Spliceosomal mRNA splicing
RNA polymerase II pre-transcription
Porphyrin metabolism
Large ribosomal subunit biogenesis
Centrosome maturation
Metal ion SLC transporters
Additional TP53-regulated cell cycle genes
AXIN recruitment to the membrane
Rev interactions with host proteins
RNA polymerase I promoter clearance
Neddylation
Ornithine decarboxylase regulation
Cytoplasmic translation
Minor mRNA splicing pathway
Mediator complex
Steroid metabolism
Dephosphorylation
Actin folding by CCT/TRiC
G1 G2 G3 G4 G5 G6 G7 G8 G9 G10 G11 G12 G13 G14 G15 G16 G17 G18 G19 G20 G21 G22 G23 G24 G25 G26 G27 G28 G29 G30 G31 G32 G33 G34 G35 G36 G37 G38 G39 G40 G41 G42 G43
Perturbation group
−log10(BH q)
0 20 ≥40
Fraction of group genes
3% 15% 40%
c Pathway enrichment across gene modules
31 representative terms across 33 gene modules
P1 P2 P3 P4 P5 P6
Innate immune system
Porphyrin metabolism
Cellular respiration
Cytoplasmic translation
Plasma membrane amino acid transport
Cholesterol biosynthesis
DNA metabolic process
Mitotic cell cycle
Capped pre-mRNA processing
Spliceosomal mRNA splicing
RNA polymerase II pre-transcription
Protein targeting to mitochondria
Mitochondrial translation
Nuclear/cytosolic rRNA processing
Large ribosomal subunit biogenesis
Neddylation
Intraflagellar transport
Endoplasmic reticulum stress response
Glycosaminoglycan metabolism
Membrane trafficking
Actin filament organization
Negative regulation of DNA transcription
Amino acid regulation of mTORC1
Cilium assembly
Chromatin-modifying enzymes
Protein ubiquitination
Activation of GTPase activity
Generic transcription pathway
Lipid metabolism
Regulation of response to biotic stimulus
Nuclear/cytosolic tRNA modification
M1 M2 M3 M4 M5 M6 M7 M8 M9 M10 M11 M12 M13 M14 M15 M16 M17 M18 M19 M20 M21 M22 M23 M24 M25 M26 M27 M28 M29 M30 M31 M32 M33
Gene module
−log10(BH q)
0 20 ≥40
Fraction of module genes
3% 15% 40%
d Module responses by perturbation split
G9 Mitochondrial protein import
M5 Amino acid transport
Mean difference
0.2 0 −0.2
Train Val Test Unassayed
M3 Cellular respiration
0.2 0 −0.2
Train Val Test Unassayed
G37 Cytoplasmic translation
M4 Cytoplasmic translation
Mean difference
0.2 0 −0.2
Train Val Test Unassayed
M16 Proteasome/NEDD8
0.2 0 −0.2
Train Val Test Unassayed
e Held-out responses and training profiles
G9 15 test genes
EIF2B3
NARS
GRPEL1
PAM16
QARS
EIF2S1
GFER
RARS2
PRELID1
OPA1
HSCB
ISCU
TRMT10C
EIF5A
WDR5
−1 −0.5 0 0.5 1
G37 8 test genes
RPL8
RPL9
RPL18
RPL13
RPL35A
RPL10
RPL10A
RPL11
−1 −0.5 0 0.5 1
Spearman ρ across 33 modules
Own training group
Other training groups (median)

**Fig. S9. Perturbation groups, gene modules and held-out responses.**
(Related to Fig. 7)

**a,** Overlap between 43 perturbation groups and 33 functional modules. Each row gives the percentage of group members in each module among the 5,632 genes assigned to both. ARI, adjusted Rand index. The adjusted Rand index across these genes was 0.232.

**b,** Enrichment of 41 representative terms across 43 perturbation groups. No term met the enrichment criteria for G40.

**c,** Enrichment of 31 representative terms across 33 functional modules. Colored strips in **a** and **c** mark the six biological programs (P1–P6). In **b** and **c**, dot area shows the fraction of group or module genes annotated to each term and color shows $-\log_{10}(q)$, capped at 40. Dots require at least three overlapping genes and $q < 0.05$ (one-sided hypergeometric tests with Benjamini–Hochberg correction within each library). The background comprised 5,653 genes in **b** and 5,632 in **c**. The dot plots follow the enrichment display in D-SPIN.[32]

**d,** Module responses by data split for G9 and G37. Each group is shown for the two modules with the largest absolute mean responses among training targets. Each point shows the mean expression change across module genes for one perturbation, excluding the targeted gene. Bars show split means. Responses are measured for assayed targets and predicted for unassayed targets.

**e,** Similarity of held-out responses to training profiles in G9 (15 test targets) and G37 (8). For each test target, paired points show the Spearman correlation across 33 modules with its own group’s mean training profile (blue) and the median correlation with the other 37 eligible group profiles (gray).

### Supplementary Table Legends

Each table is supplied as a separate Excel workbook.

**Table S1. Evaluated test perturbations by dataset and method.** (Related to Fig. 2)
Counts of distinct test targets evaluated by each method across 12 datasets in Fig. 2. The combined Frangieh benchmark counts each target once even when it occurs in all three contexts. FusePert’s 62 targets correspond to 186 target–context evaluations.

**Table S2. K562 ablation configurations.** (Related to Fig. 3)
Each entry identifies the panel, configuration and change relative to full FusePert in Fig. 3 and Fig. S2. The configurations use the same K562 split and training seeds 2026–2030.

**Table S3. Hallmark pathways and readout gene membership in held-out K562.** (Related to Fig. 4)
The two worksheets give pathway coverage and the readout genes used to calculate pathway responses in Fig. 4e and Fig. S3h. The 38 retained pathways have at least 10 readout genes and at least 20% coverage of the original gene set.

**Table S4. Perturbation conditions and cluster membership in the Norman landscape.** (Related to Fig. 5)
The 5,565 conditions in Fig. 5e are annotated by target genes, experimental measurement status, Leiden cluster, phenotype, candidate erythroid status and UMAP coordinates.

**Table S5. Cluster response genes and pathway enrichment in the Norman dataset.** (Related to Fig. 5)
Ranked upregulated and downregulated genes and their significant pathway enrichments are reported for the nine candidate erythroid clusters in Fig. S4. The worksheets also cover the response directions shown for C6 and C18 in Fig. 5f.

**Table S6. KnockTF 2.0 experiments curated for the K562 response benchmark.** (Related to Fig. 7)
We assembled the K562 reference from the KnockTF 2.0 human catalogue. The table gives the original GEO or ENCODE accession and screening outcome for each of 205 experiments. Of the 195 experiments with matching catalogue and profile factor labels, 121 covering 102 distinct factors were evaluated in Fig. 7b and Fig. S7b.

**Table S7. Gene membership in K562 perturbation groups and functional modules.** (Related to Fig. 7)
For each of 5,653 genes, the table reports group, module, program, perturbation split, experimental assay status and expression readout membership. Module and program entries are blank for the 21 genes outside the functional network.

**Table S8. Functional annotation of K562 perturbation groups.** (Related to Fig. 7)
Group size, numbers of training, validation, test and unassayed perturbation genes, and representative enrichment results for the 43 groups in Fig. 7.

**Table S9. Functional annotation of K562 gene modules.** (Related to Fig. 7)
Module size, readout membership, program assignment and representative enrichment results for the 33 functional modules in Fig. 7. No term qualified for M18.

**Table S10. Top enriched terms for K562 perturbation groups and functional modules.** (Related to Fig. 7)
Up to five terms per group or module and gene set library are ranked by BH q-value. Each has $q < 0.05$ and at least three overlapping genes. The table gives enrichment statistics and the identities of overlapping genes.

**Table S11. Perturbation datasets used in this study.** (Related to Figs. 2–7)
Cell models, perturbation modalities, analysis cohorts, related figures and public data sources. The first worksheet counts cells retained after preprocessing, including controls. The second records cross-context, paired-perturbation and validation cohorts separately. The pooled Frangieh analysis reuses cells from its three constituent contexts.

**Table S12. External resources and network comparison methods.** (Related to Figs. 1–7)
Biological priors, identifier mapping, gene set libraries, external network benchmarks and comparison methods. Resource releases, file identifiers and source links identify the inputs used in the analyses.
